# Impact of microbial metabolism on magnesium potassium phosphate cement under radioactive waste disposal relevant conditions

**DOI:** 10.64898/2026.12.17.774844

**Authors:** Ananya Singh, Raphael Margreiter, Christopher Boothman, Katherine Morris, Dirk Engelberg, Samuel Shaw, Jonathan R. Lloyd

## Abstract

Typically, disposal of radioactive waste relies on cement for construction as a key barrier for their safe isolation. While ordinary Portland cement (OPC) formulations are commonly considered, their elevated pH and high carbon footprint has driven interest in phosphate-based alternatives such as magnesium potassium phosphate cements (MKPC) as wasteform materials as they may offer high durability with lower pH porewaters, while maintaining conditions favorable to radionuclide retention. However, microbial activity in disposal environments including Geological Disposal Facilities (GDFs) may alter cement integrity, with phosphate in MKPC potentially serving as a nutrient source to support growth. To investigate this, MKPC pellets were prepared and incubated with GDF relevant groundwater and a microbial inoculum under anaerobic conditions at 30°C for six months, with different treatments including biostimulation with lactate, nitrate, and with additional soluble phosphate amendments. In nitrate-amended systems with lactate and added phosphate, to support microbial growth, pH stabilized at ∼9 and microbial activity was observed. SEM-EDS analyses revealed secondary Mg-, P-, and Ca-rich biomineral precipitation, while confocal microscopy showed an increase in size of surface cavities, and XCT pore analysis indicated an increase in total pore counts after six months of incubation. By contrast, no significant change was observed in the control (no-added carbon) system. These results demonstrate that MKPC may be impacted by microbial processes, including both biomineralization and biodegradation processes under disposal-relevant conditions, highlighting the need for long-term experiments and modelling to resolve their suitability for radioactive waste disposal.

## 1. Introduction

Radioactive waste disposal remains a challenge for countries utilizing nuclear power^1,2^. Safe and permanent disposal of higher activity radioactive waste is a long-term global challenge. Geological disposal facilities (GDFs), which isolate waste deep underground, are the internationally preferred solution^3^. GDFs offer a long-term disposal solution for high/intermediate level radioactive wastes (H/ILW), incorporating a multi-barrier system comprising the waste form, engineered barriers, and the surrounding host rock as a natural geological barrier^4,5^.

Typically, cement plays an essential role in the construction and performance of GDFs, serving both as a structural material and as a backfill. Portland cement (PC) composites are readily available, inexpensive, and durable, and the preparation of PC grouts is straightforward even under remote operational conditions^6^. Its versatility and durability have made it a key component of the engineered barrier system^7,8^.

However, the extremely high pH (≥ 12.5) of ordinary Portland cement (OPC)-based systems may adversely affect the stability of other engineered barrier materials; for example, bentonite, a key component of the multi-barrier system for HLW disposal, is considered sensitive to alkaline conditions^9–13^. This has prompted research into alternative low-pH cement formulations that optimise the multi-barrier system. Several low-pH cements have been proposed and tested, including blended cements (e.g., OPC with silica fume or blast furnace slag)^14,15^, calcium sulfoaluminate (CSA) cement^16^, limestone calcined clay cement (LC3)^17^, the CEBAMA mix (OPC, blast furnace slag, and silica fume)^13^, and many other novel formulations designed to maintain long-term chemical and physical stability within a GDF environment^18–21^.

In addition, the high pH of the Portland-based cement matrix is intended to assist in the immobilization of radionuclides through the formation of less soluble hydroxide species and sorption to mineral phases. Despite these advantages, there is increasing awareness that PC composites may not be suitable for immobilizing or encapsulating all intermediate-level waste (ILW) types present in the inventory. The highly alkaline porewaters generated by PC can promote corrosion of certain reactive metals, resulting in hydrogen generation and potential volumetric expansion or gas pressurization that may compromise wasteform integrity^6^. This is particularly relevant for reactive metal waste streams such as Magnox swarf derived from mechanically decanned Mg-alloy fuel cladding from Magnox reactors, and U-containing metallic wastes^6^. Moreover, the production of OPC is associated with a high carbon footprint, contributing to approximately 5–8% of global CO₂ emissions^22–24^. Although supplementary filler materials such as blast furnace slag (BFS) and silica fume (SF) offer lower-emission alternatives, their availability is likely to be limited^22–24^.

In this context, low-pH phosphate-based cements, particularly magnesium potassium phosphate cement (MKPC), are emerging as promising alternatives^25–29^. MKPC consists of a crystalline K-struvite network with incorporated unreacted MgO and filler grains, which reacts to form K-struvite (MgKPO₄·6H₂O) in contact with water as described in the following reaction (Formula 1)^30–32^.

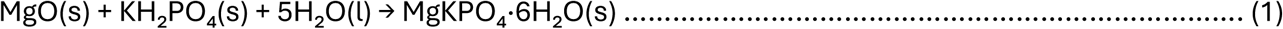

While OPC, blended cements, and other low-pH formulations have been studied under disposal-relevant conditions^33,34^, research on MKPCs under disposal conditions remains limited. Evaluating chemical and mechanical integrity is critical for building a robust safety case for radioactive waste disposal. Additionally, the interactions between MKPC and radionuclides require further investigation to assess long-term containment performance^26,35–38^. Emerging studies have also highlighted the potential for groundwater infiltration and microbial colonization in GDF environments over extended timescales^39–48^. Hence, it is important to understand the impact of (bio)geochemical processes on MKPC performance and integrity.

Phosphorus, a key component of MKPC, is an essential element in microbial growth and metabolism, playing a role in nucleic acid synthesis, energy transfer, and protein synthesis^49–52^. It is a vital component of DNA, RNA, ATP, and phospholipids^53,54^. Numerous studies have demonstrated that microorganisms can extract phosphorus from mineral matrices through various biochemical processes, including bio-weathering and acidification^55–57^. Recent research on phosphorus-rich glass conducted by Thorpe et. al., 2024^58^, revealed that microbial communities were able to mobilize phosphorus from the glass structure, leading to material degradation under anoxic conditions relevant to radioactive waste disposal. Given that the elemental composition of MKPC may also support microbial activity, it is important to explore its biogeochemical stability under disposal relevant conditions.

This study evaluates the impact of microbial metabolism on MKPC over a six-month period under anoxic conditions representative of radioactive waste disposal. In many scenarios, following GDF closure, groundwater ingress is expected to lead to saturation over time, potentially introducing water and additional electron donors/acceptors from the waste and from material degradation. These conditions may support the growth of microbial communities where MKPC is used. In this microcosm study, the following experimental conditions, (i) bio-stimulated with carbon, and (ii) bio-stimulated with carbon and soluble phosphate, were compared to (iii) no added carbon controls to investigate the extent of cement biodegradation. Nitrate was added as an electron acceptor in these anaerobic systems to support microbial growth, as it is present in some ILWs e.g., reprocessing residues^59^, decontamination reagents^47,48^, or from the degradation of grouted ion-exchange materials^60^. The experiments explored the potential impact of microbial colonization on MKPC under GDF-relevant conditions.

## 2. Materials and Methods

Microcosm experiments were set up containing MKPC tablets and artificial groundwater^61^, and were incubated in the dark under anaerobic conditions at 30°C for six months, with lactate as the carbon source and electron donor and nitrate as the electron acceptor. To study MKPC biodegradation in different scenarios, systems biostimulated with carbon alone (no added phosphate) or with carbon and phosphate were compared with a no-added-carbon control. Experimental samples were analyzed using geochemical methods (IC, ICP-AES, pH), mineralogical analyses (SEM-EDS, FT-IR, XRD), geometrical and structural analysis (laser confocal microscopy, micro-XCT), and microbial community analysis (16S rRNA gene sequencing). Geochemical modelling for different time points of the experiment was conducted using PHREEQC software package to predict the behavior of key phases expected in the MKPC system. Modelling was performed using the CEMDATA 18.1 database and its phosphate cement extension [30], as well as parts of the ThermoChimie11a database for the inclusion of periclase (MgO). Hazenite (Mg_2_NaK(PO_4_)_2_·14 H_2_O) was manually added with logK=24±2 from an estimation by Xu et al., (2023)^62^. This informed synthesis of experimental results by indicating likely under/oversaturation of different mineral phases expected (Supplementary Figure S1).

### 2.1 Groundwater

Synthetic groundwater was prepared, containing CaCl_2_, 1.21 g/L; MgCl_2_.6H_2_O, 3.73 g/L; NaCl, 18.3 g/L; KCl, 0.627 g/L; NaHCO_3_, 0.428 g/L; Na_2_SO_4_, 4.99 g/L; Na_2_SiO_3_.5H_2_O, 0.023 g/L, and informed by relevant lower strength sedimentary rock groundwaters^61^. The starting pH of the synthetic groundwater was adjusted to pH 7.8.

### 2.2. Cement tablets

MKPC tablets were prepared from MgO (53–500 µm, BET surface area ∼ 1.2 m2/g: from MgO light (VWR, assay ≥ 97.0%) calcined for 6 h at 1300°C), potassium phosphate monobasic (KH_2_PO_4_, SigmaAldrich, ACS reagent ≥ 99.0%), 18.2 MΩ·cm ultrapure water, boric acid (B(OH)_3_; VWR, AnalaR) and pulverised fly ash (PFA; ScotAsh, EN450) using a formulation adapted from Gardner et al., 2021^26^.

Calcination of MgO and the addition of B(OH)_3_ decrease the reactivity of the MgO, thereby allowing sufficiently low reaction rates for the formation of monolithic cement^63^. This mixture was stirred for 45 minutes at ∼ 300 rpm to form a smooth cement paste. The cement paste was then cast in small tablet molds (∼6 mm in height and ∼10 mm in diameter) and air-dried for 28 days before demolding. Prior to use in microcosms, the cement tablets were ground and polished on one side to create a flat surface using EcoMet grinder/polisher. Grinding was done using grinding paper of P#800 (∼size 22 µm, Buehler CarbiMet) and for polishing different polishing suspensions (Buehler MasterPrep and Buehler MasterMet 2) and polishing cloths were used including triden (6 µm), micro-cloth (5–0.02 µm) and chemoment (1–0.02 µm). The tablets were then cured in deionized water for two weeks, with the water being replaced every 24 hours to leach soluble, unreacted phosphate from the surface of cement. After 15 days, the phosphate concentration in leachate was at the limit of detection and the pH of the leachate stabilized at approximately 9.8. The MKPC cement tablets were then added to microcosm experiments.

### 2.3. Microbial inoculum

Sediment slurry (pH 11.7) was collected from a depth of ∼20 cm at a well characterized, calcite-rich legacy lime working site in Harpur Hill, Derbyshire, UK which has been used extensively as a source of microbial inocula for radioactive waste disposal microbiology studies^45,47,48,64^. The sample was stored in sterile bottle at 10°C in the dark and used within eight weeks of collection. This high-pH sediment is enriched in calcium and silicate, making it relevant to disposal systems where cement has been used^44^. An enrichment culture was then developed to obtain a sediment-free, anaerobic microbial inoculum from Harpur Hill sediment while minimizing the introduction of exogenous phosphate and volatile fatty acids (VFAs) into the experimental system. The enrichment was carried out in five sequential steps using 100 mL of freshwater minimal medium (FMM)^65^ supplemented with 15 mM lactate and 30 mM nitrate (Supplementary Table 1). All media were autoclaved and degassed prior to use to maintain sterile and anoxic conditions. The first bottle was inoculated with 5 g of Harpur Hill sediment and incubated at 30°C under anaerobic conditions. After 5 days, 1 mL of the culture was transferred to a fresh bottle containing the same enrichment medium. This was repeated for a total of five enrichment steps to reduce the sediment content and adapt the microbial community to the medium conditions. At the enrichment endpoint, the culture had a pH of 9.3 and an optical density (OD_600_) of 0.94. Before using in the microcosm experiments, the final culture was centrifuged, and the resultant cell pellet washed three times with deionized water and resuspended in 100 mL synthetic groundwater (Section 2.1).

### 2.4. Microcosm set-up

Anaerobic microcosms were established to investigate microbe–MKPC cement interactions. All microcosms were prepared in triplicate in 50 mL serum bottles containing 30 mL of synthetic groundwater and an MKPC cement tablet, leaving approximately 20 mL of headspace. Prior to inoculation, the headspace was purged with nitrogen to establish anaerobic conditions. All microcosms were incubated at 30°C in the dark for six months. Aliquots (∼1 mL) of the liquid phase were periodically sampled under anaerobic conditions for geochemical and microbial analyses.

Six systems were established, comprising biotic and abiotic treatments (Supplementary Table 2). The bio-stimulated system with carbon contained 15 mM lactate as the electron donor, 15 mM nitrate as the electron acceptor, and 1 mL of Harpur Hill enrichment inoculum in synthetic groundwater with a MKPC tablet. A second bio-stimulated system with phosphate was prepared in parallel with the addition of 3.7 mM Na₂HPO₄ as a soluble phosphate source. To evaluate the role of nitrate, parallel sets of both the bio-stimulated systems were also prepared “without” nitrate, serving as negative controls. Two control systems were included: (i) an (abiotic) control consisting of synthetic groundwater and one MKPC tablet, and (ii) a (biotic) control containing synthetic groundwater, MKPC tablet, and 1 mL of Harpur Hill enrichment inoculum, but no added electron donor or electron acceptor.

Preliminary experiments demonstrated complete removal of lactate, nitrate, and phosphate from their respective bio-stimulated systems within one month. Therefore, to maintain consistent experimental conditions over the six-month incubation period, lactate, nitrate, and phosphate were re-supplemented at monthly intervals to the same concentrations in the corresponding systems.

### 2.5. Geochemical analysis

The pH was measured using a Denver Instrumental digital meter and a Fisherbrand FB68801 electrode, routinely calibrated with pH 7, 10, and 12 buffers (Thermo Fisher Scientific). The samples were centrifuged for 10 min at 14,000*g*, and supernatants were filtered before analysis by ion chromatography (IC) and inductively coupled plasma atomic emission spectroscopy (ICP-AES). A Dionex ICS5000 IC was used to measure the concentration of anionic species (selected volatile fatty acids, nitrate, nitrite, and sulphate). Supernatants were diluted 200-fold in deionized water prior to analysis. ICP-AES measurements of calcium, magnesium, phosphorus, and potassium were performed using a PerkinElmer Optima 5300 ICP-AES instrument. Filtered supernatants were diluted in a 2% (v/v) nitric acid solution before analysis.

### 2.6. Mineralogical analysis and imaging

#### 2.6.1. X-ray Diffraction (XRD)

After six months of incubation, a white precipitate was observed in all the treatments except the only “groundwater” with no-inoculum control system. These precipitates were sampled and characterized by XRD using a Bruker D2 Phaser diffractometer with a Cu Kα X-ray source (wavelength 1.54 Å) in a 5^◦^– 90^◦^ 2θ range, with 0.5 s measurement time per 0.02^◦^ increment.

#### 2.6.2. Scanning Electron Microscopy (SEM) and Energy Dispersive X-ray Spectroscopy (EDS)

At the end of the 6-month experiment, cement tablets were carefully extracted from the microcosm bottles in an anaerobic chamber using a sterilized steel wire and gently rinsed with deionized water to remove any loose particles from the surface. Before SEM imaging, the cement tablets (0.6 cm in height and 1.0 cm in diameter) were dried in the anaerobic chamber and mounted onto the SEM sample holder. Analysis was performed on a FEI Quanta 650 FEG(E)SEM operated at 15 KeV in low vacuum (60 bar) with solid state diode BSE detector. Corresponding EDS spectra and map of the mineralized deposits were collected using Bruker XFlash 6 | 30 Silicon Drift detector (SDD) with 30 mm^2^ active area and 600 kcps max at 15 KeV from all samples.

#### 2.6.3. Laser confocal microscopy

The morphology and width of craters on the cement surface were analyzed with a Keyence VK-X200 3D laser confocal microscope with a laser wavelength of 480 nm at 10x magnification, using a 2 µm step size and standard resolution (1024 x 768 pixels). The scanned surfaces were stitched and aligned using VK Stitching software for further processing. The acquired data were processed using MultiFileAnalyzer following reference surface levelling and the application of dark cut level (DCL) image processing to exclude unreliable height measurements associated with low reflected intensity. Surface cavities were systematically compared across all cement tablets, and three-dimensional confocal laser microscopy reconstructions, profile images, and depth plots were subsequently generated.

#### 2.6.4. Micro X-ray Commuted Tomography (µ-XCT)

Cement samples were characterized by µ-XCT using a Zeiss VersaXRM620-DCT (Zeiss Metrology, Oberkocken, Germany). The Scout and Scan application was used, with 0.4× optical magnification, giving a pixel size of 5 µm with 4.5 s exposure time for each X-ray image. 80 kV with a beam current of 87.48 µA was used for all scans. A large dataset of 3201 slices was obtained for each scan, with 3D volume reconstruction performed after correcting for centre shift and beam hardening. The images were saved as TXM files and segmented using the Avizo 2020.2 software package (Thermo Fisher Scientific). Segmentation of pores, surface carbonates, and cement phases was conducted using the histogram range tool and interactive thresholding techniques. Label analysis was utilized to determine the pore diameters. Pores were classified into four groups based on their equivalent diameters using a sieve analysis tool (100- 200 µm, 200-300 µm, 300-400 µm, and 400-800 µm). Identical processing methods were applied consistently across all sample data. (Further detailed protocols are given in Supplementary Section 3).

### 2.8. Microbial community analysis

#### 2.8.1. DNA Extraction

A DNeasy PowerLyzer PowerSoil Kit (Qiagen, Manchester, United Kingdom) was used for extracting DNA from 800 µL aliquots of sediment slurry. The extracted 16S rRNA gene fragments were amplified using the Polymerase Chain Reaction (PCR) with 8F (5′-AGAGTTTGATCCTGGCTCAG-3′) primers and 1492R (5′-TACGGYTACCTTGTTACGACTT-3′) primers. After amplification, the DNA was subjected to agarose gel electrophoresis and stained using TAE buffer and SYBR Safe DNA stain. Stained DNA was observed under UV light, and the target ∼1,500 base pair products were identified by comparison with a DNA ladder of varying fragment length. Experimental controls were performed to check for reagent contamination.

#### 2.8.2. 16S rRNA Gene Sequencing

An Illumina MiSeq platform (Illumina, San Diego, CA, USA) was used to sequence 16S rRNA gene PCR amplicons targeting the V4 hypervariable region (forward primer 515F, 5′-GTGYCAGCMGCCGCGGTAA-3′; reverse primer 806R, 5′-GGACTACHVGGGTWTCTAAT-3′) for 2 x 250-bp paired-end sequencing (Illumina)^66,67^. PCR amplification was performed using a Roche FastStart High Fidelity PCR System (Roche Diagnostics Ltd, Burgess Hill, UK) in 50 µL reaction volumes under the following conditions: initial denaturation at 95^◦^C for 2 min, followed by 36 cycles of 95^◦^C for 30 s, 55^◦^C for 30 s, 72^◦^C for 1 min, and a final extension step of 5 min at 72^◦^C. PCR products were purified and normalized to approximately 20 ng per sample using the SequalPrep Normalization Kit (Thermo Fisher Scientific, Loughborough, UK). The normalized PCR amplicons from all samples were pooled in equimolar ratios. The sequencing run was performed with a 4.5 pM sample library, spiked with 4.5 pM PhiX to a final concentration of 12%, following the method outlined by Schloss and Kozich. Raw sequences were imported into QIIME2 q2cli v2021.04^68^. The sequences were trimmed with cutadapt, visually inspected with demux, and denoised with DADA2^69^ to remove PhiX contamination, trim reads, correct errors, merged read pairs and removed PCR chimeras. Representative ASV sequences and their abundances were extracted by feature-table^70^. QIIME2 plugins were executed with DADA2 quality settings “–p-trunc-len-f” of 190 and “–p-trunc- len-r” of 170. Taxonomical assignment was obtained with the q2-feature classifier plugin^71^ using the classify-sklearn naïve Bayes taxonomy classifier^72^ against the Silva v138 99% reference sequence database^68,73^. Contaminant sequences identified in extraction and PCR controls were manually removed. This process was performed for all the treatments after day 3, 114, and 164.

## 3. Results

A suite of experiments was conducted to investigate the potential for microbial leaching of phosphorus from MKPC. The bio-stimulated system with added carbon (lactate) and nitrate was used to determine whether microbes could mobilize phosphate from the cement when provided with sufficient electron donor and acceptor to support metabolism. Treatments inoculated with Harpur Hill sediments and supplied with added carbon (lactate), but no nitrate were used to determine if microbes could ferment the lactate supplied and/or utilize sulphate present in the groundwater as an alternative electron acceptor and served as “no nitrate” control. To further investigate whether microbial metabolism was limited by phosphorus availability in the MKPC, systems with added phosphate were also included, both with added nitrate and without added nitrate. The “groundwater” abiotic system without added carbon or microbial inoculum served as an abiotic control to assess the leaching of cement when in contact with groundwater alone. A control incubation containing groundwater and a microbially active Harpur Hill inoculum, but no added carbon was used to determine whether the cement itself contains electron donor and nutrients to support microbial growth. Preliminary experiments demonstrated complete removal of lactate, nitrate, and phosphate from their respective systems within one month. Therefore, to maintain consistent experimental conditions over the six-month period, lactate, nitrate, and phosphate were re-supplemented monthly in the respective systems. Geochemical, mineralogical, and microstructural data from all systems were compared to evaluate the extent of cement alteration under these different biogeochemical conditions, along with any changes in microbial community structure.

### 1.1. Geochemical results

In the carbon (lactate) bio-stimulated systems, with and without nitrate amendment, the pH remained close to 8.9 ± 1.2 for both treatment throughout the experiment (Figure 1A). In the added nitrate treatment, the lactate was metabolized within a month dropping from 9.7 ± 0.4 mM to 0.1 ± 0.04 mM with acetate production (Figure 1B). This was combined with nitrate reduction to nitrite, which was further reduced in the system within a month (Figure 1C). Supplementation of lactate and nitrate every month sustained microbial metabolism for six months. An electron-balanced equation for lactate decomposition to acetate coupled with nitrate reduction to nitrite is provided in Supplementary Section 4. In contrast, lactate accumulated in the no-nitrate treatments due to monthly additions, with only minor conversion to acetate (Figure 1B). A significant drop in calcium ion concentrations, from approximately 12.6 ± 1.6 mM to 0.7 ± 0.3 mM (Figure 1D), was observed along with fluctuation in magnesium ion concentrations between 52.2 ± 1.8 mM to 40.1 ± 1.8 mM in carbon bio-simulated systems, with and without added nitrate (Figure 1E). Phosphorus concentrations were higher in the added-nitrate treatment (0.65 ± 0.1 mM) compared to the no-nitrate treatment (0.14 ± 0.03 mM), indicating phosphorus leaching in the nitrate-reducing system (Figure 1F). Potassium showed the opposite trend, with a lower concentration in the nitrate-amended (22.3 ± 0.2 mM) than in the nitrate-free treatment (26.9 ± 1.5 mM) (Figure 1G).

**Figure 1:**
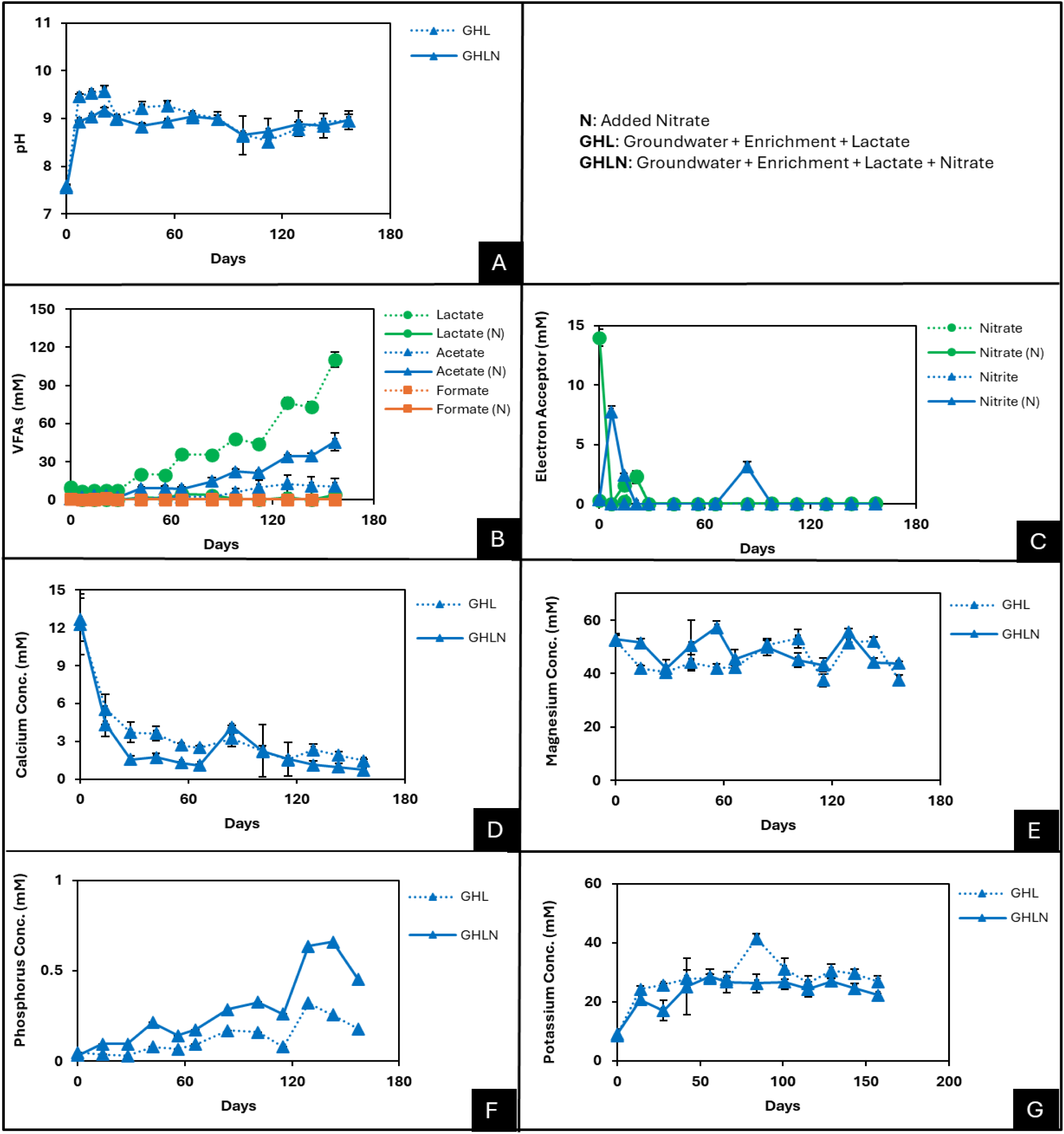
Represents geochemical (pH, IC and ICP) results of and bio-stimulated with carbon (GHL and GNLN). (A) pH, (B) VFAs, (C) electron acceptors), (D) calcium concentration, (E) magnesium concentration, (F) phosphorus concentration, and (G) potassium concentration.

In the system that was bio-stimulated with carbon and phosphate, the addition of phosphate to the groundwater led to an immediate reduction in pH from 8.4 ± 0.1 to 7.6 ± 0.1 in both no-nitrate and added nitrate treatments (Figure 2A). However, with time, in the nitrate-amended treatment, the pH increased from 7.9 ± 0.1 to 9.1 ± 0.3 in the experiment due to nitrate reduction (Figure 2A). Monthly addition of lactate, phosphate, and nitrate sustained microbial activity in this system over the six months experiment. In the nitrate amendment treatment, lactate was metabolized into acetate over time (Figure 2B). Nitrate was sequentially reduced to nitrite and potentially further to nitrogen or other denitrification intermediates within a month (Figure 2C). This is further supported by the electron balance equation for lactate decomposition and nitrate reduction (Supplementary Section 5). The monthly addition of phosphate to both no-nitrate and nitrate treatment were evident as phosphorous (P) spikes, observed in solution at the respective time points (Figure 2F). This P spike was followed by a decrease in the phosphorous concentration until the next P addition. This decrease was much more pronounced in the added-nitrate treatment, presumably due to enhanced microbial activity due to denitrification. This phosphate trend was accompanied by a significant, continuous decrease in calcium (7.7 ± 2.6 mM to 0.6 ± 0.1 mM) and magnesium (41.3 ± 1.5 mM to 5.3 ± 5.5 mM) concentrations (Figure 2D and 2E). A significate decreases in potassium concentrate in nitrate amended treatment was observed (17.5 ± 2.0 mM) as compared to no-nitrate treatment (25.7 ± 0.6 mM) of bio-stimulated with carbon and phosphorus system (Figure 2G).

**Figure 2:**
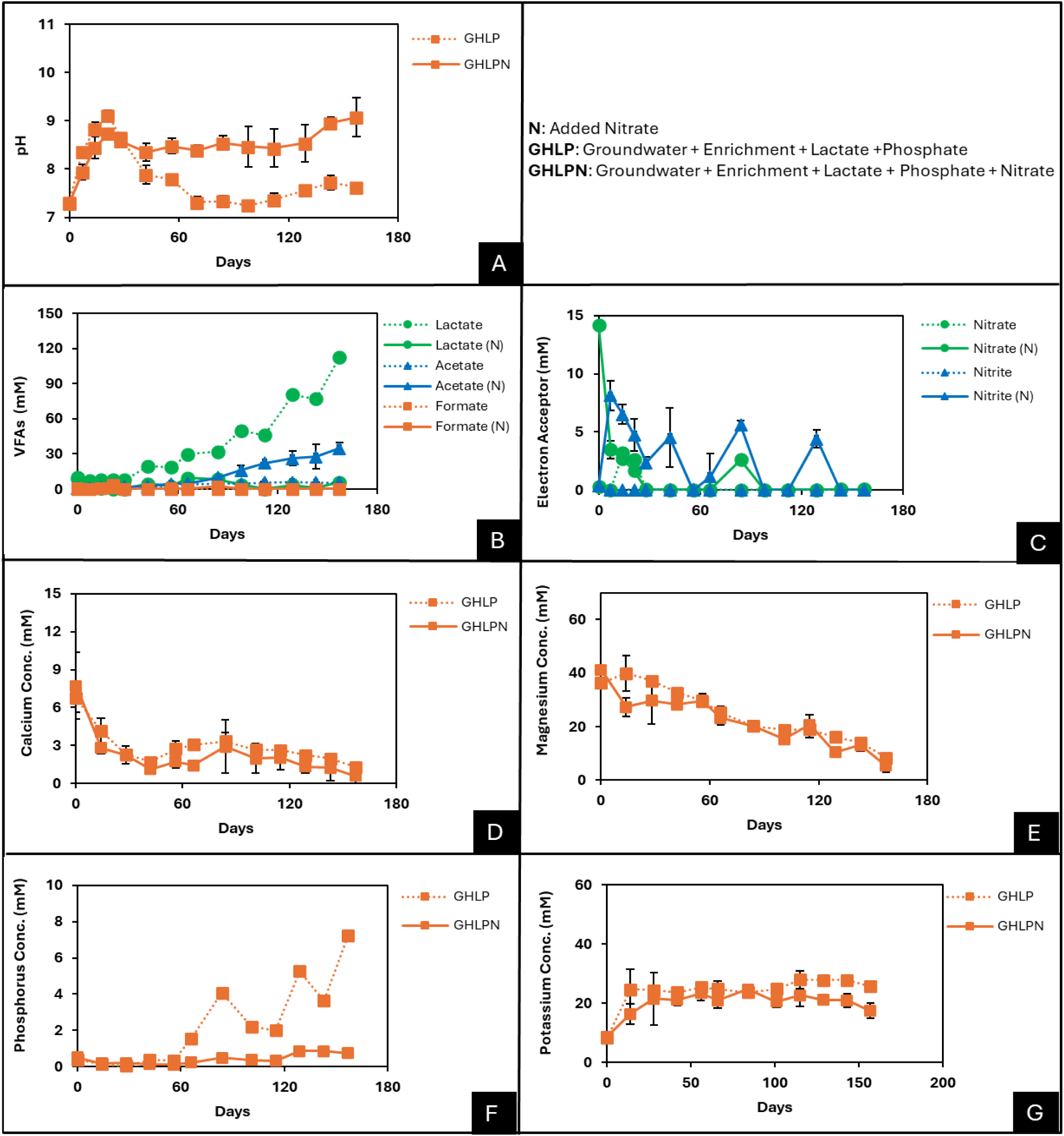
Represents geochemical (pH, IC and ICP) results of and bio-stimulated with carbon and phosphate (GHLP and GNLPN). (A) pH, (B) VFAs, (C) electron acceptors), (D) calcium concentration, (E) magnesium concentration, (F) phosphorus concentration, and (G) potassium concentration.

The control system with no-added carbon in both with and without enriched inoculum treatment were set up to monitor the leaching behaviour of MKPC, reached an equilibrium pH of 9.3 ± 0.3 (Figure 3A). Due to the absence of added carbon and nitrate, the concentrations of volatile fatty acids (VFAs) (Figure 3B) and nitrate (Figure 3C) remained negligible over a period of six months. In the same period, the calcium ion concentration in the artificial groundwater decreased from 9.9 ± 1.3 mM to 1.0 ± 0.1 mM (Figure 3D) while the magnesium ion concentration remained relatively stable around 43.0 ± 5.3 mM (Figure 3E). The soluble phosphorus concentrations remained negligible throughout the experiment (Figure 3F). Potassium levels also remained stable around 28.0 ± 3.6 mM following an initial leaching phase from the MKPC within the first 15 days (Figure 3G).

**Figure 3:**
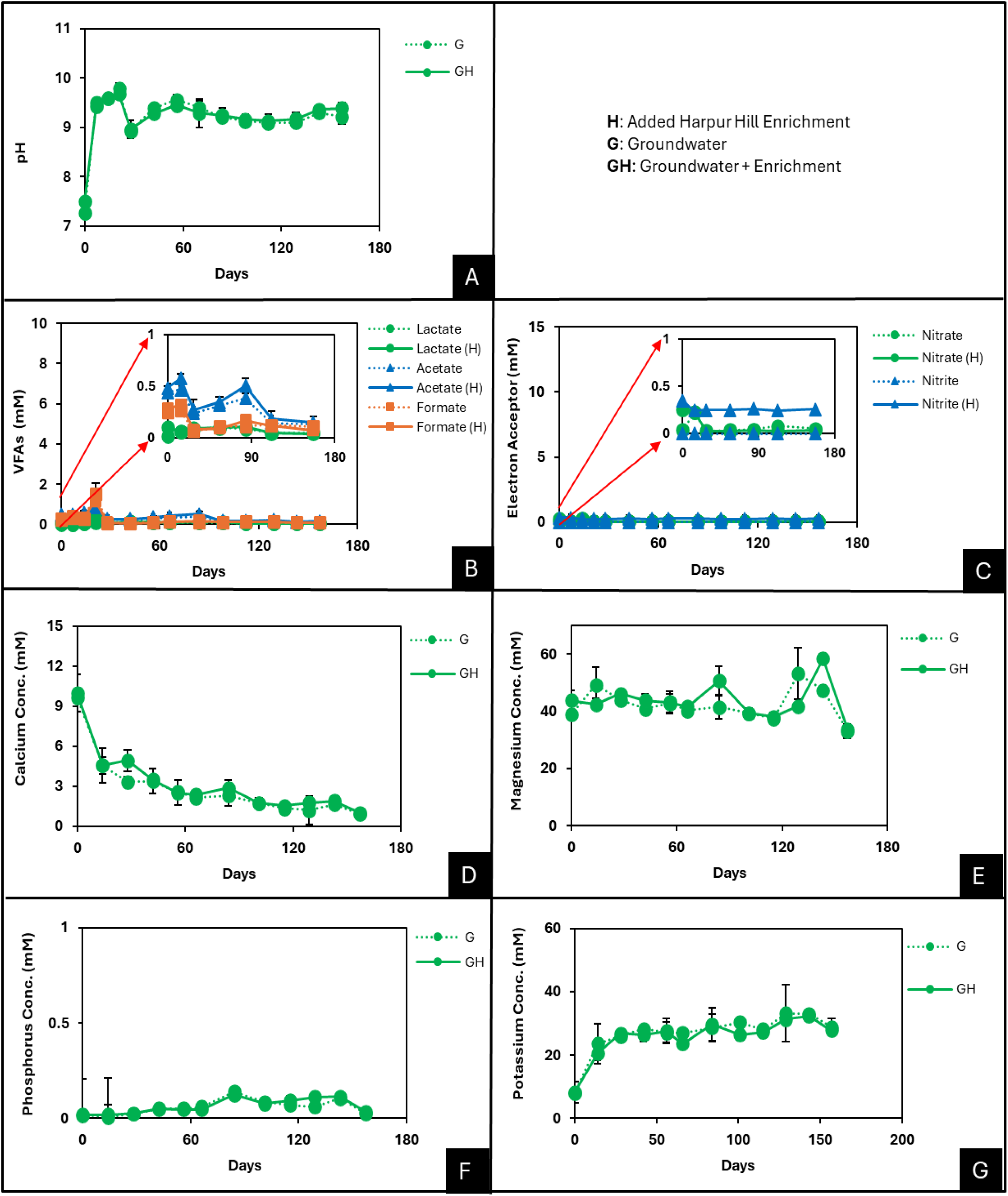
Represents geochemical (pH, IC and ICP) results of control (G and GH). (A) pH, (B) VFAs, (C) electron acceptors), (D) calcium concentration, (E) magnesium concentration, (F) phosphorus concentration, and (G) potassium concentration.

### 1.2. Mineralogical phases

Changes in the mineralogical composition of the cement tablets were also monitored across all systems during incubation. Untreated cement tablets examined under SEM displayed dominance of spherical minerals on the surface (Supplementary Figure S2). EDS spectra of the surface revealed peaks corresponding to Mg, O, Si, and P across a range of sample areas (Supplementary Figure S2). XRD identified k-struvite (KMgPO_4_·6H_2_O), periclase (MgO), hazenite (MgFe_2_O_4_), and silica oxide (SiO_2_) as the principal crystalline phases present (Supplementary Figure S3). To address the limited quantity of surface deposit available for XRD, the precipitate formed in solution was collected by centrifugation and analyzed. SEM and EDS indicated that these solution precipitates and cement surface deposits were compositionally related. For example, well-developed rhombohedral crystals rich in Ca, Mg, and P appeared in the microcosms bio-stimulated with carbon and phosphate, matching morphological and elemental signals between solution and surface (Supplementary Figure S4). However, due to the thin layer of surface deposit, direct unquivocal phase identification using XRD was not possible. Although SEM and EDS provided evidence supporting clear compositional similarities between the solid collected from solution and the surface deposits, it is possible that differences could exist in crystallinity or in minor phases confined to the surface, which may remain undetected by bulk XRD analysis.

In the carbon bio-stimulated microcosms, SEM images showed enhanced surface deposition on cement pellets with EDS peak of Ca, Mg, P, Si, and O in comparison to controls (Figure 4A and 4B, respectively). Precipitates were recovered from the treatment fluid by centrifugation. EDS mapping of those precipitates revealed compositional differences between no-nitrate and nitrate treatments of the carbon bio-stimulated systems. Calcium-rich minerals were more abundant with added-nitrate (Figure 4D) compared to no-nitrate treatment (Figure 4C). Notably, phosphate EDS peaks in the precipitates from nitrate treatment (Figure 4D) were higher than in no-nitrate treatment suggesting phosphate enrichment may be occurring (Figure 4C). This correlates with the higher aqueous phosphate concentrations measured by ICP-AES for bio-stimulate with carbon system (Figure 1F) indicating dissolution and reprecipitation of phosphate-based mineral in added-nitrate treatment. XRD analysis of the no-nitrate treatment could not be conducted because the amount of precipitate obtained was insufficient for reliable measurement. In contrast, the added-nitrate treatment showed clear diffraction peaks corresponding to huntite (Mg_3_Ca(CO_3_)_4_), aragonite (CaCO₃), and monohydrocalcite (CaCO_3_·H_2_O) (Figure 7A). Although EDS elemental mapping indicated the presence of phosphate-bearing phases in the nitrate free treatment, these minerals were not detected by XRD, suggesting that they were either present in minor quantities compared to the cement pellet and/or were poorly ordered.

**Figure 4:**
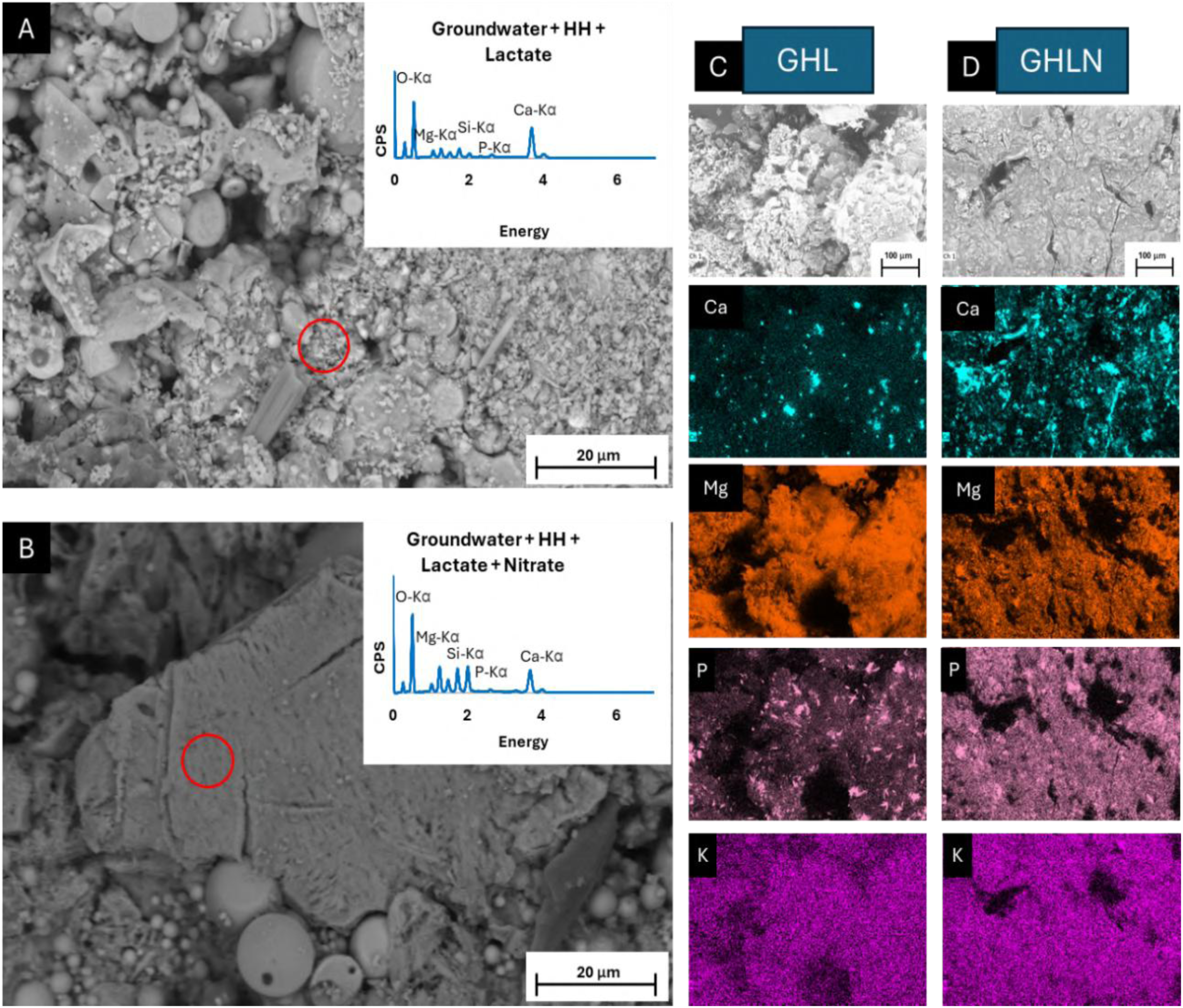
Representation of mineralogical phase and bio-stimulated with carbon (GHL for no-nitrate treatment; GHLN for nitrate treatment). (A) SEM image with EDS spectra for GHL system. (B) SEM image with EDS spectra for GHLN system. (C) EDS map of the precipitate obtained from GHL system (element: Ca, Mg, P, and K).

The SEM images showed extensive deposition of orthorhombic minerals across the cement surface, on pellets retrieved from the carbon and phosphate biostimulated microcosms. A substantial amount of white precipitate was observed both on the cement surface and in the solution from the no-nitrate and nitrate treatment. EDS spectra of deposits on the cement surfaces for both the treatments revealed strong peaks for Mg, P, Ca, and O (Figure 5A and 5B, respectively). This was further evident with the EDS mapping of the precipitated solids showing abundant Mg and P spatial distribution in both the treatments (Figure 5C and 5D). The K signal in EDS mapping was strong for mineral precipitated in the nitrate treatment as compared to no-nitrate system (Figure 5C and Figure 5D). XRD analysis of precipitates recovered from the no-nitrate treatments, identified baricite ((Mg,Fe)_3_(PO_4_)_2_·8H_2_O) and vivianite (Fe_3_(PO_4_)_2_·8H_2_O) as major phases (Figure 7B), while those from added nitrate treatments showed dominant peaks for baricite ((Mg,Fe)_3_(PO_4_)_2_·8H_2_O), bobierrite (Mg_3_(PO_4_)_2_·8H_2_O), and vivianite (Fe_3_(PO_4_)_2_·8H_2_O) (Figure 7C). These observations were also supported by FTIR data (Supplementary Figure S5).

**Figure 5:**
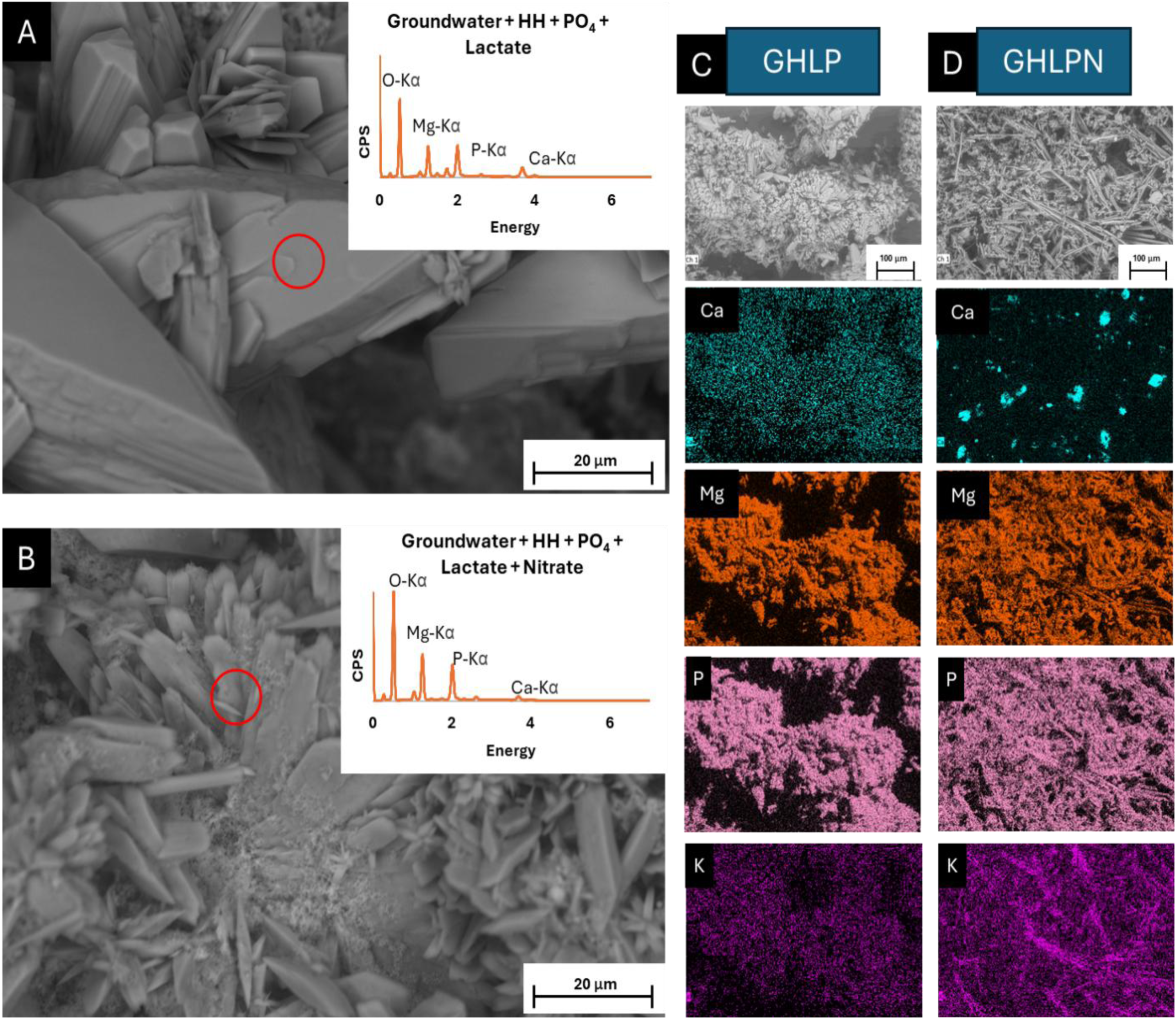
Representation of mineralogical phase of and bio-stimulated with carbon and phosphate (GHLP for no-nitrate treatment; GHLPN for nitrate treatment). (A) SEM image with EDS spectra for GHLP system. (B) SEM image with EDS spectra for GHLPN system. (C) EDS map of the precipitate obtained from GHLP

In the control systems, surface alteration and mineral deposition were minimal. SEM images for both the systems showed smooth surfaces with EDS signals of Mg, P, Si and O observed throughout the sample and Ca was observed in deposited minerals (Figure 6A and 6B, respectively). The deposition of calcium-rich minerals aligned with the observed decrease in calcium concentrations reported in the ICP-AES solution data (Figure 3D). No precipitation from the solution in the no inoculum in groundwater control system was obtained, hence, no EDS mapping and XRD was possible. The EDS mapping of samples from control with only inoculum in groundwater showed localized Ca and Mg signals (Figure 6C), which were confirmed as aragonite (CaCO3) and huntite (Mg_3_Ca(CO_3_)_4_) by XRD analysis (Figure 7D).

**Figure 6:**
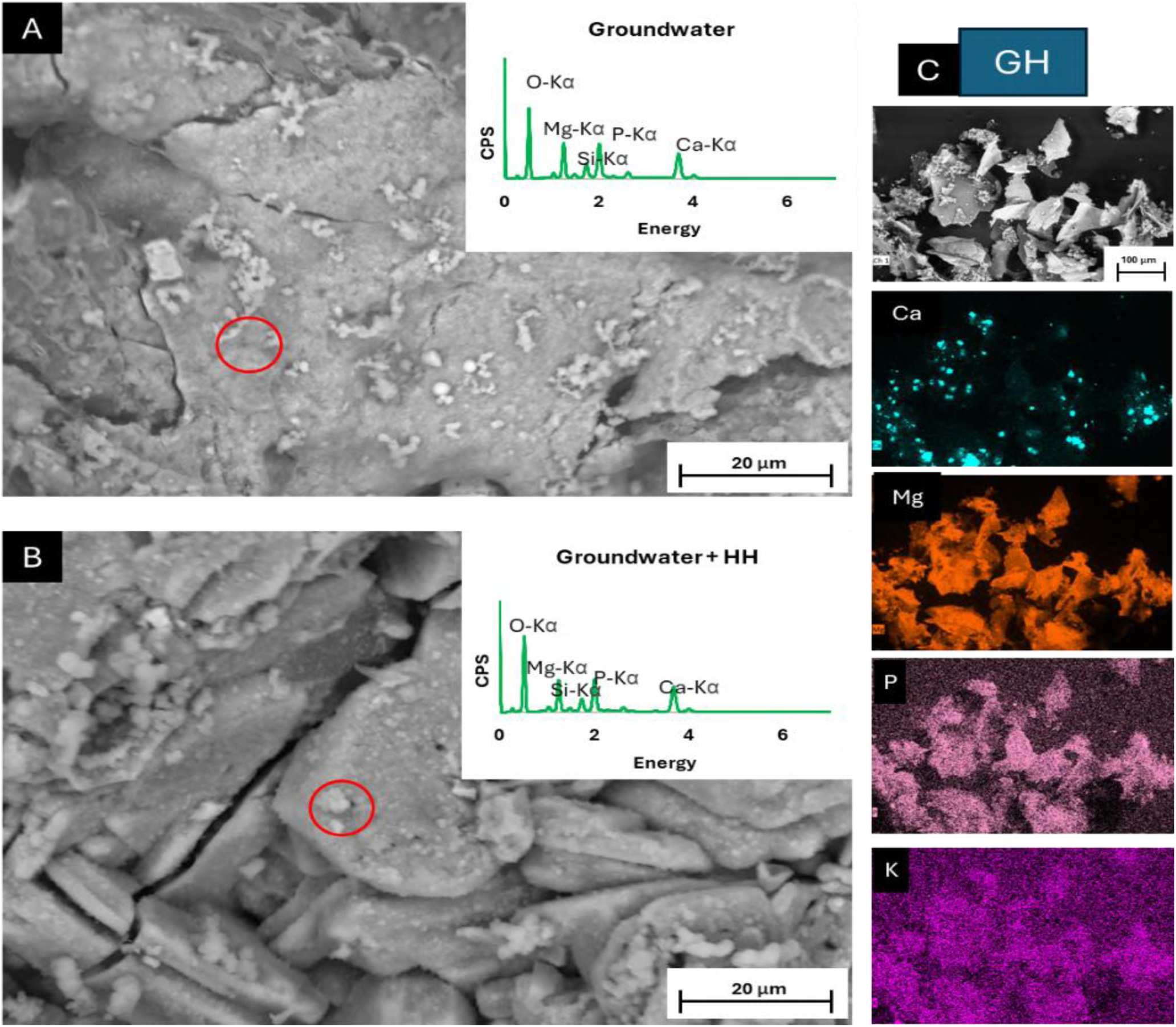
Representation of mineralogical phase of control (G for no-inoculum treatment; GH for added-inoculum treatment). (A) SEM image with EDS spectra for G system. (B) SEM image with EDS spectra for GH system. (C) EDS map of the precipitate obtained from GH system (element: Ca, Mg, P, and K).

**Figure 7:**
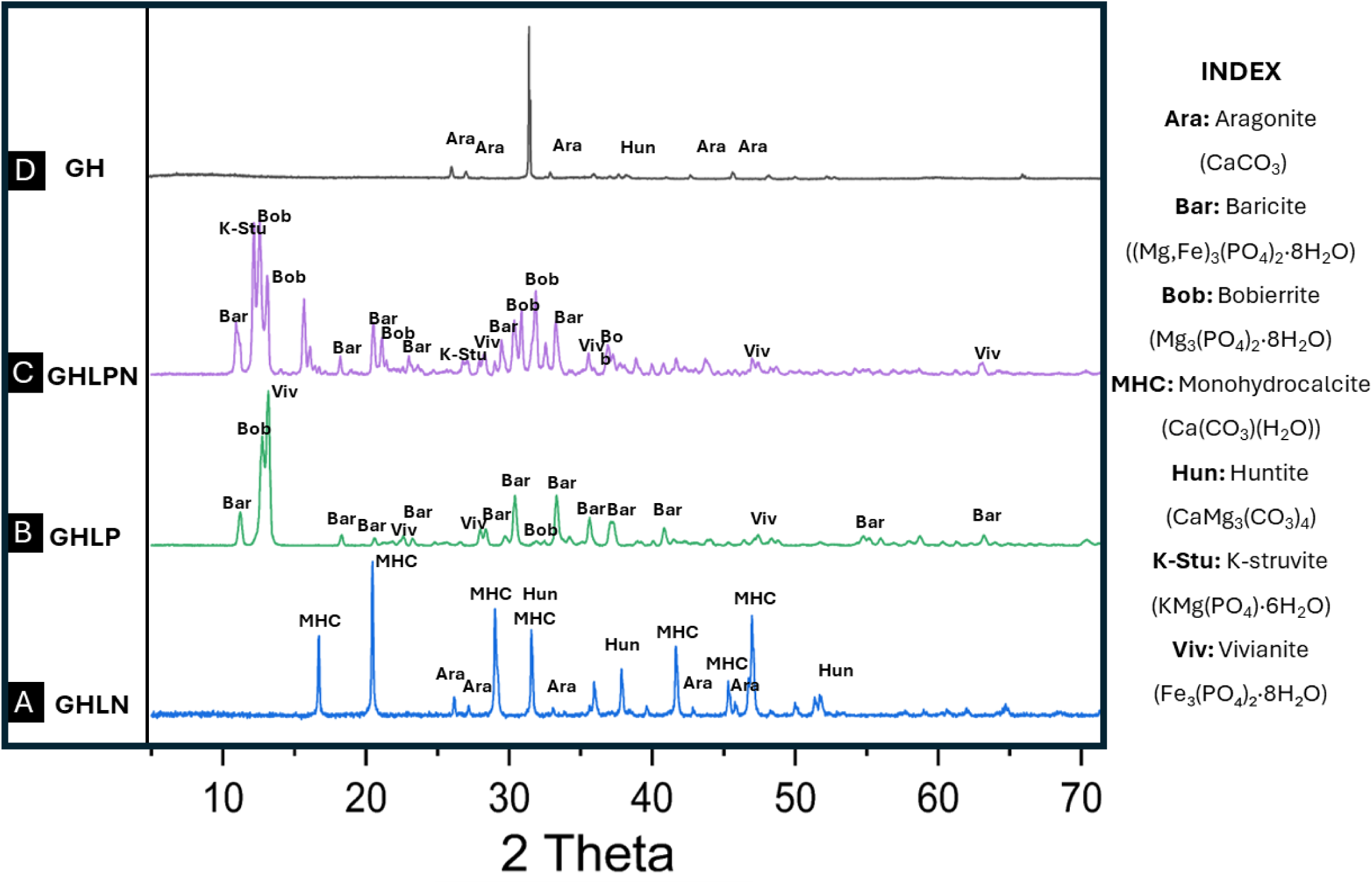
XRD results on the precipitated powder from, bio-stimulated with carbon and nitrate (GHLN; A), bio-stimulated with carbon, phosphate, and nitrate (GHLP; B and GHLPN; C) and control (D) (No precipitate could be obtained from G and GHL system).

### 1.3. Cement (micro) structure characterization

Given that both the systems bio-stimulated with carbon and carbon-phosphorus exhibited microbial activity and cement surface alteration with nitrate amendment, these two treatments were selected for further surface characterization using laser confocal microscopy and 3D micro-XCT for pore analysis. Confocal scans revealed progressive changes in surface morphology over the six-month experimental period in both systems (Figure 8A, added carbon; Figure 8B, added carbon-phosphorus). In the added carbon system, a slight reduction in surface cavity depth was observed, likely due to mineral deposition (Figure 8A). The added carbon-phosphorus system, in contrast, exhibited more pronounced changes, including increased surface roughness, widening of surface cavities, and reduced cavity depth (Figure 8B). These changes were corroborated by comparing 2D orthoslices of day-0 and month-6 samples obtained from XCT scans of the nitrate-amended carbon-phosphorus system (Supplementary Figure S6). Although mineral deposition on the cement tablet surface was not visible to the naked eye in this

**Figure 8:**
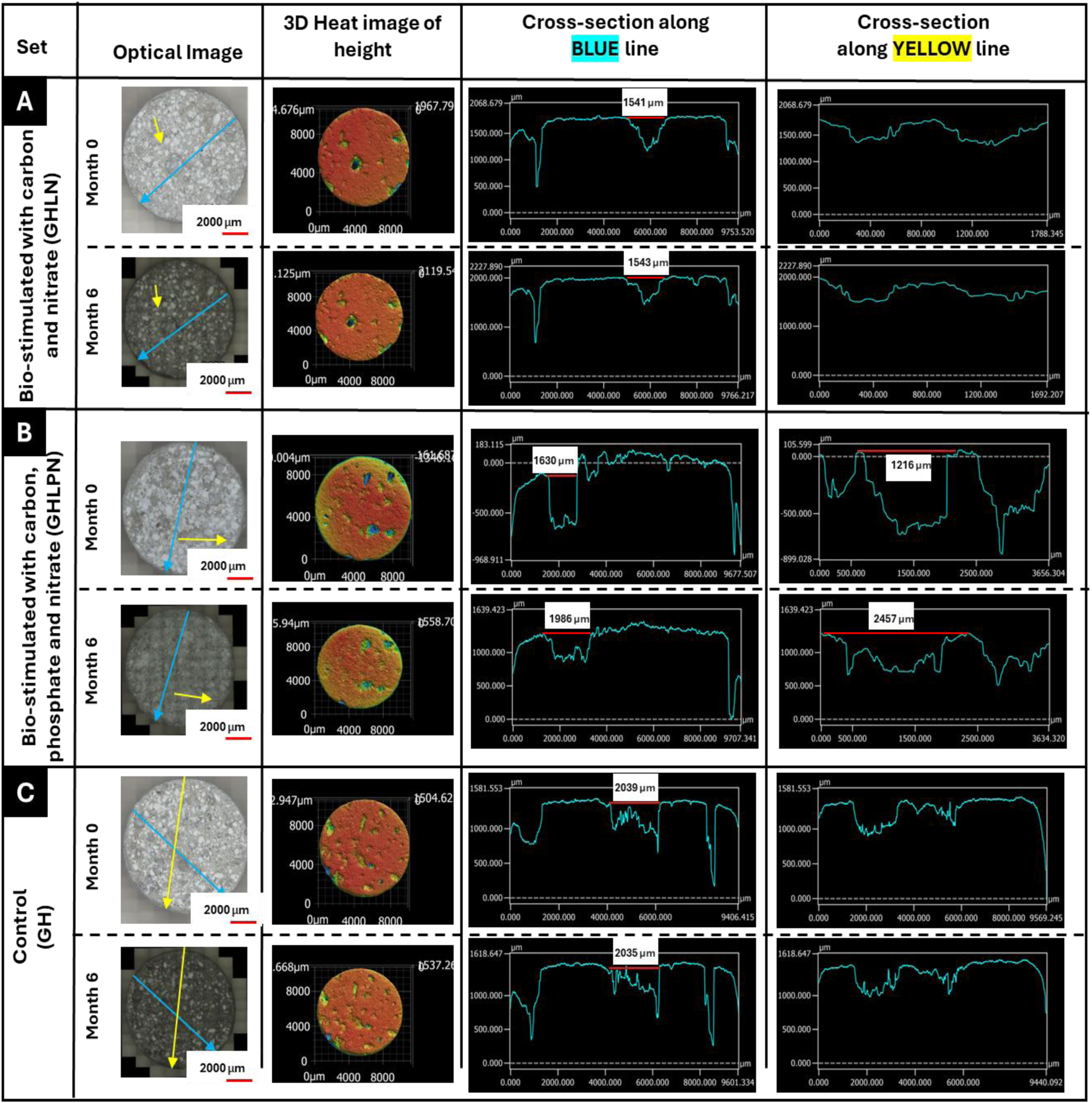
Confocal microscopy surface comparison of cement tablets before (Month 0) and after (Month 6) curing in various microcosms. (A) Bio-stimulated carbon and nitrate (GHLN), (B) Bio-stimulated carbon, phosphate, and nitrate (GHLPN), (C) Microcosm amended with an enrichment inoculum, without added nutrients (GH). Cross-section for pit width and depth of month 0 and month 6 of each of system were compared.

system (Figure 9A), XCT imaging revealed distinct zones of deposition (Figure 9B), and orthoslices showed clear filling of cavities within the cement (Figure 9C). Pore count analysis further confirmed this pore filling, showing a decrease in pore frequency within the 250–750 µm diameter range specifically in the nitrate-amended carbon-phosphorus system, with no equivalent decrease observed in the nitrate-amended carbon system (Supplementary Figure S8). By comparison, laser confocal microscopy of the cement samples from control with groundwater and inoculum without carbon showed no significant change in surface roughness over the six-month period (Figure 8C).

**Figure 9.**
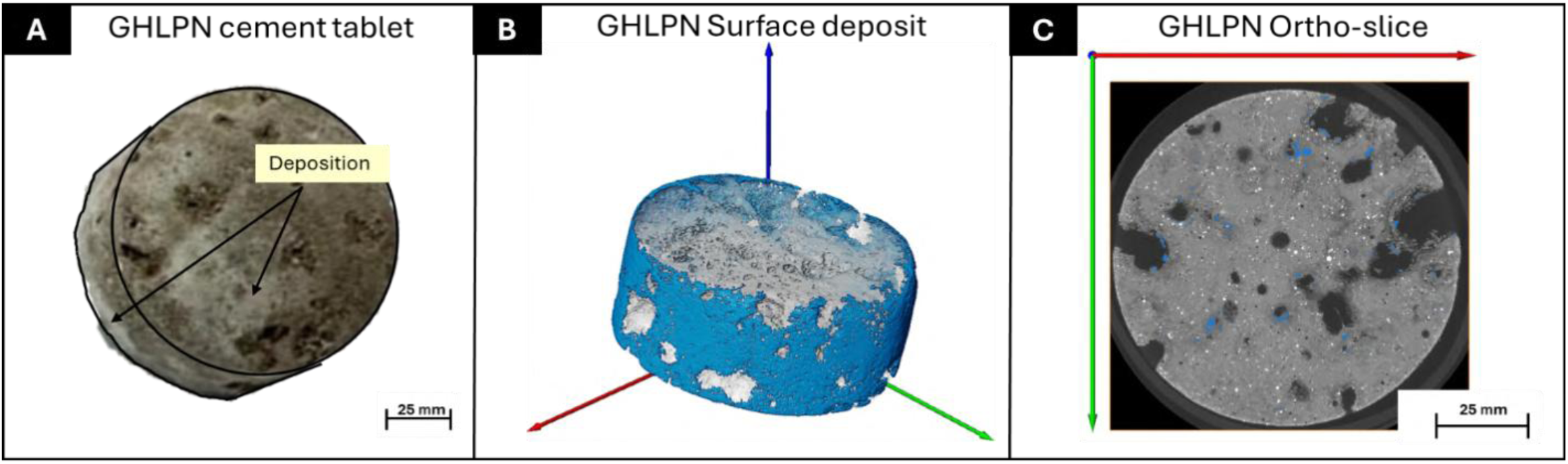
: XCT scan and processed images for bio-stimulated with carbon, phosphate and nitrate system (A) white precipitation on the surface of cement tablet, (B) XCT segmented image of deposition of the surface, (C) ortho-slice showing mineral precipitation in and round surface pits. (The blue color is segmentation color given to deposited mineral).

To complement the laser confocal microscopy observations and to assess potential leaching from the cement, weight loss was monitored in each system by comparing the sample weights from month 0 to month 6. All samples were rinsed with DI water and dried before weighing. The weight loss observed in the systems bio-stimulated with carbon, phosphate and nitrate system was 1.5% and bio-stimulated with carbon and nitrate system was 1.1%, while the no-carbon control system showed a weight loss of 2.9% (Supplementary Figure S7). Interestingly, despite the observed weight loss, mineral deposition in the bio-stimulated with carbon, phosphate and nitrate system appeared to contribute to surface mineralization (Figure 9).

### 1.4. Microbial Community and 16S rRNA Gene Sequencing

PCR-based high-throughput 16S rRNA gene sequencing was used to characterize microbial communities present in the high-pH Karpur Hill sediment inoculum and to track community changes in samples collected on day 157 (experimental endpoint) compared to day 0 (experimental start). No amplifiable DNA was detected by PCR in the control systems, suggesting the absence or very low abundance of viable microbial cells without the addition of the inoculum (Supplementary Figure S9).

In the other systems, the predominant phylogenetic classes in the initial enrichment were Gammaproteobacteria (55–60 %) and Clostridia (20–22 %) (Figure 10). After six months, no DNA was recovered from the no-nitrate variant of the bio-stimulated with carbon system, indicating a very low abundance of viable microbial cells due to the lack of an appropriate added electron acceptor. However, in the nitrate-amended counterpart and in systems bio-stimulated with carbon and phosphate, the dominance of Gammaproteobacteria and Clostridia was maintained (Figure 10).

**Figure 10:**
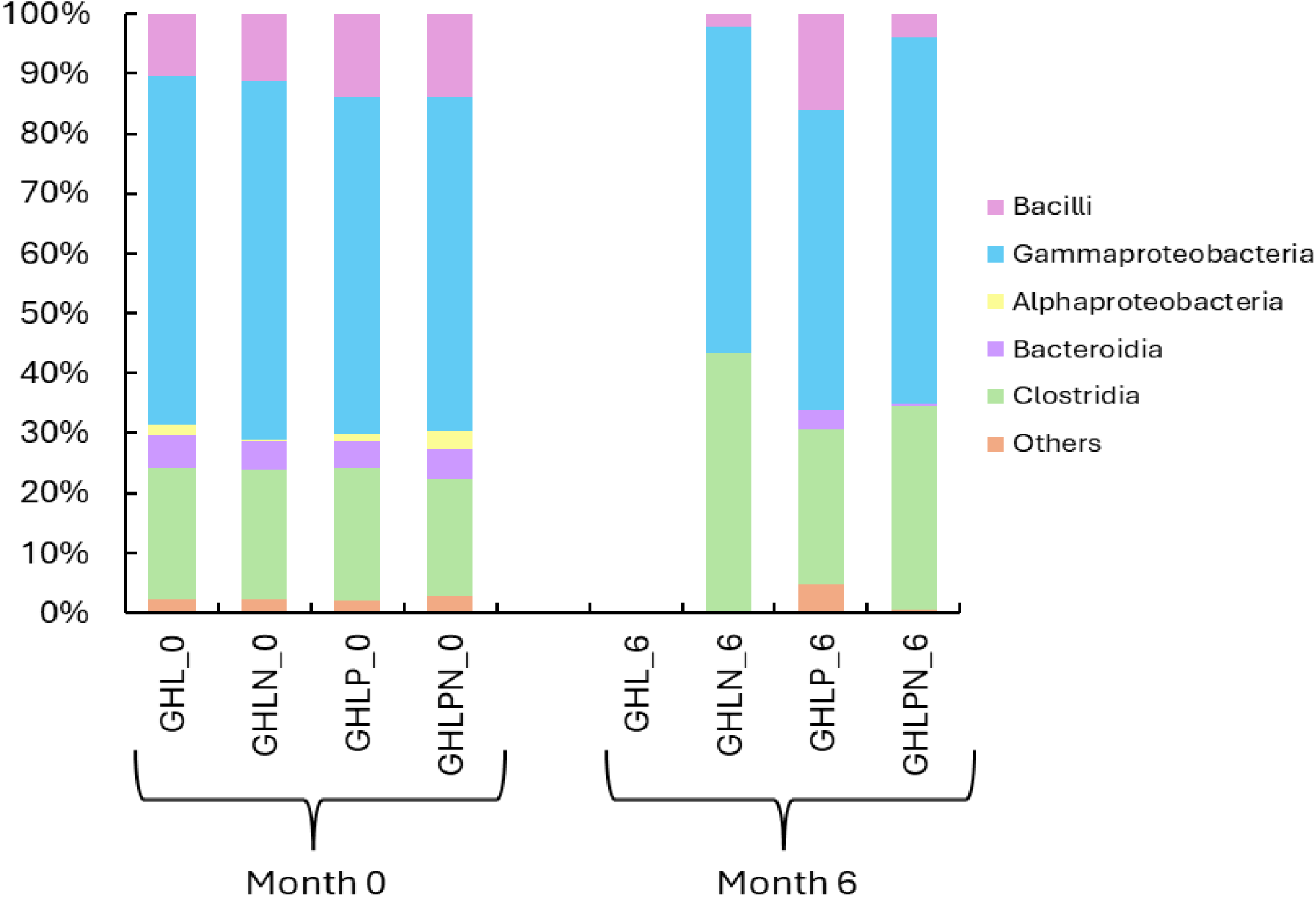
Microcosm microbial community profiles from analysis of 16S rRNA genes amplified by PCR from the incubation systems at day 0, and day 157 (class level affiliations). No DNA could be recovered from 6 months sample of GHL system.

At the genus level, Gammaproteobacteria sequences closely matched members of the genus *Pseudomonas* (54–61 %), while Clostridia sequences aligned with genera such as *Proteiniclasticum* and *Acetobacterium* (Supplementary Figure S10). Many *Pseudomonas* species are alkaliphilic, facultative anaerobes capable of heterotrophic nitrate reduction^74–76^.

The presence of fermentative organisms affiliated with the Clostridia suggests that fermentation of lactate and acetate also occurred alongside nitrate reduction in the nitrate-amended systems. Clostridia such as *Acetobacterium* and *Proteiniclasticum* are obligate anaerobes known for using lactate as a carbon and energy source via fermentative pathways^77^.

## 5. Discussion

The control systems equilibrated at a pH of ∼9, with negligible microbial activity due to the absence of VFAs and electron acceptors. To understand the impact of microbial metabolism on MKPC stability, the bio-stimulated systems were compared against the control systems. Initial leaching of cement for 15 days prior to experimental treatments ensured minimal further release of phosphorus and potassium ions into the groundwater. During experimental incubation, calcium ions from the groundwater were sequestered onto the cement, while magnesium ions reached dynamic equilibrium. The formation of huntite and aragonite as Ca- and Mg-rich secondary minerals on the cement surface, identified by XRD and SEM–EDS data, suggests abiotic mineral transformation and reprecipitation occurred over time. Despite some weight loss noted in the cement samples over six months, no significant increase in Mg, K, or P concentrations were noted in the synthetic groundwater, implying that dissolution products were either reprecipitated or adsorbed onto the cement surface, stabilizing the system. Over six months, consistent microstructural features were observed by laser confocal microscopy and XCT, which support limited cement alteration in the absence of microbial influence. In the bio-stimulated system with added carbon but no nitrate, microbial activity appeared limited due to the absence of a suitable electron acceptor. Although SEM images revealed secondary mineral precipitation, the lack of nitrate likely restricted metabolic activity to fermentation or sulphate utilization pathways. Consequently, geochemical and microstructural changes in this system were modest compared to nitrate-amended treatments.

In contrast, the bio-stimulated system with carbon and nitrate exhibited clear evidence of microbial activity, as indicated by the consumption of VFAs and nitrate, along with a sustained pH near 9. This environment is favorable for alkaliphilic, nitrate-reducing genera such as *Pseudomonas,* known to be alkali-tolerant and alkaliphilic denitrifiers.^78,79^. In the system bio-stimulated with carbon, the elevated phosphorus concentration in the nitrate-supplemented treatment suggests slow but enhanced phosphorus leaching, likely driven by enhanced microbial metabolism. The initial increase in potassium concentrations indicated early dissolution/leaching, followed by a decrease in concentration indicating re-absorption or precipitation onto the cement surface (supported by EDS maps showing even potassium distribution). However, since MKPC is inherently rich in potassium, confirming this hypothesis is challenging. Microbial consumption of lactate in the nitrate-supplied treatment also led to carbonate formation at pH 9, for example huntite, aragonite, and monohydrocalcite, which are well known metastable minerals that form when Mg levels are high^80^. The formation of these secondary mineral phases likely contributed to the observed reduction in porosity, as supported by the pore analysis of the XCT scans of the cement tablets. However, despite evidence of mineral precipitation, no significant change in the overall mass of the treated cement tablets was observed. The concurrent occurrence of mineral precipitation and negligible net mass change suggests that mineral formation was accompanied by dissolution of pre-existing cement phases. This apparent balance between dissolution and re-precipitation under lactate- and nitrate-amended treatment indicates that microbial activity resulted in a net stabilising effect on the cement matrix.

Contrasting results were noted in the systems stimulated with carbon and phosphate, but lacking nitrate. In this system, phosphate additions lowered the pH to ∼7.6. Reactions of added phosphate with calcium and magnesium in the solution led to the formation of flower-shaped, prismatic minerals consistent with reported calcium/magnesium phosphate morphologies at near-neutral pH^81^. These phases were confirmed by EDS mapping and XRD analysis, revealing minerals rich in Mg, Ca, and P, such as the Mg- and Fe-containing phosphate minerals baricite and vivianite. Their formation is likely associated with the availability of minor amounts of Fe derived from the cement matrix under the reducing conditions of the system^82,83^.

By contrast, in the nitrate-amended counterpart, denitrification resulted in an increase in pH ^74,84^. At elevated pH (∼9), added phosphate predominantly exists as HPO₄²⁻ and PO₄³⁻ species^85,86^. These anions readily co-precipitate with calcium or magnesium ions, contributing to the formation of secondary mineral phases^87,88^. The rapid consumption of lactate, phosphate, and nitrate indicates active microbial processes throughout the experiment. SEM imaging revealed small, orthorhombic crystals, and XRD analysis confirmed the presence of bobierrite^89^, a naturally occurring microbially induced magnesium phosphate mineral^90,91^, alongside baricite and vivianite. Normally, iron (Fe²⁺) tends to dominate phosphate mineral formation (forming vivianite) because it reacts readily with phosphate. This mineral assemblage suggests that Fe^2+^ was oxidized to Fe^3+^, which could have been coupled to microbial processes such as denitrification (nitrate-reduction coupled Fe(II) oxidation; NRFO)^92,93^. This mechanism would reduce the availability of Fe^2+^ for vivianite or baricite precipitation, thereby favoring the formation of Mg-rich phosphate minerals such as bobierrite^94^. Geochemical modelling using PHREEQC predicted bobierrite formation under baseline artificial groundwater conditions in all systems. However, its XRD detection exclusively in the nitrate amended treatment of bio-stimulated with carbon and phosphate system suggest that bobierrite precipitation here may be governed by the oxidation and resulting low availability of Fe^2+^ due to microbial denitrification, which limits the formation of competing Fe-phosphate minerals^94^. This observation was further supported by EDS elemental maps of no-nitrate versus added-nitrate treatment of this system, which showed co-localization of Mg, Ca, and Fe, indicating the formation of mineral assemblages enriched in these ions (Supplementary Figure S11).

Additionally, enhanced microbial activity in the nitrate-supplemented treatments may have contributed to overcoming kinetic barriers, further facilitating bobierrite crystallization under localized geochemical conditions. Reduced potassium concentrations in the solution, along with localized K and Na signals in EDS maps of cement pellets from this system, suggest that active denitrifying microbial communities may have a higher capacity to incorporate these ions into secondary minerals. Despite extensive mineral precipitation observed on the cement surface of nitrate amendment treatments, XCT analysis revealed an increase in pore count in the pellet. This can be explained by the formation of bobierrite within the system. The formation of this hydrated magnesium phosphate phase leads to a more porous and water-rich mineral structure, which can reduce the mechanical strength of the cement or mineral matrix^25,95–97^. This weakening is attributed to the incorporation of excess water within the crystal lattice, which can promote microvoid formation and diminish particle cohesion^25,95–97^, consistent with the increase in pore count observed in these experiments.

These observations suggest that microbial activity may induce simultaneous dissolution and re-precipitation processes in MKPC systems, producing surface encrustations that mask underlying internal degradation. Laser confocal microscopy further supported this with wider pit formation due to dissolution but reduced depth due to mineral infilling over six months. PCR-based 16S rRNA sequencing confirmed the presence of heterotrophic nitrate reducers, consistent with the role of denitrifying microbes in promoting cement dissolution through mineral transformation in the GHLPN system.

Overall, MKPC demonstrated relative stability in groundwater with minimal microbial activity. In the bio-stimulated system with carbon and nitrate, phosphate leaching was offset by the concurrent formation of secondary minerals such as monohydrocalcite (CaCO_3_·H_2_O) and huntite (Mg_3_Ca(CO_3_)_4_), resulting in no net change in cement tablet mass before and after treatment. However, under high microbial activity conditions stimulated by the addition of carbon, phosphate, and nitrate, this balance shifted toward net dissolution despite extensive mineral precipitation. This suggests that mineral encrustation may conceal underlying degradation, emphasizing the need for integrated microstructural analysis and modelling to fully understand cement performance in geodisposal conditions if material degradation is important.

Future research should focus on the long-term persistence and diagenetic transformation of microbially induced minerals such as bobierrite. Understanding the role of microbial communities in either preserving or compromising cement integrity, including under in situ conditions, is critical to evaluating MKPC’s suitability for long-term applications including the geological disposal of nuclear waste.

## Author Information

### Corresponding Authors

#### Ananya Singh

Radioactive Waste Disposal and Environmental Remediation National Nuclear User Facility and Williamson Research Facility, Department of Earth and Environmental Science (DEES), The University of Manchester, Oxford Road, Manchester M13 9PL, United Kingdom

#### Jonathan R. Lloyd

Radioactive Waste Disposal and Environmental Remediation National Nuclear User Facility and Williamson Research Facility, Department of Earth and Environmental Science (DEES), The University of Manchester, Oxford Road, Manchester M13 9PL, United Kingdom

### Authors

#### Raphael Margreiter

Radioactive Waste Disposal and Environmental Remediation National Nuclear User Facility and Williamson Research Facility, Department of Earth and Environmental Science (DEES), The University of Manchester, Oxford Road, Manchester M13 9PL, United Kingdom

#### Christopher Boothman

Manchester Institute of Biotechnology, The University of Manchester, Princess Street, Manchester M1 7DN, United Kingdom

#### Dirk Engelberg

Metallurgy and Corrosion, Department of Materials, The University of Manchester, Manchester M13 9PL, United Kingdom

#### Katherine Morris

Radioactive Waste Disposal and Environmental Remediation National Nuclear User Facility and Williamson Research Facility, Department of Earth and Environmental Science (DEES), The University of Manchester, Oxford Road, Manchester M13 9PL, United Kingdom

#### Samuel Shaw

Radioactive Waste Disposal and Environmental Remediation National Nuclear User Facility and Williamson Research Facility, Department of Earth and Environmental Science (DEES), The University of Manchester, Oxford Road, Manchester M13 9PL, United Kingdom

## Funding

This work was supported by the EURAD program (grant agreement number N°847593), EPSRC GREEN Centre of Doctoral Training (grant reference number EP/50/22295/1) along with the and the NERC GEOSAFE consortium (NE/Y002539/1). The X-ray CT work was supported by the Henry Moseley & National X-ray Imaging Facility (funded through EPSRC grants EP/W003333/EP/T02593X/1, EP/I02249X, EP/M010619/1, EP/F028431/1, EP/M022498/1, and EP/T02593X/1).

**Note: The authors declare no competing financial interest.**

## Acknowledgments

This research utilized the RADER National Nuclear User Facility at the University of Manchester, established with financial support from EPSRC and BEIS, under grant number EP/T011300/1. We are grateful to Dr. Roseanna Byrne and Dr. Abby Ragazzon-Smith for their analytical support and to Dr. Elizabeth Evan for her expertise and guidance with XCT scanning. We are also grateful to Sarah Wall for her help with laser confocal microscopy image analysis.

## Supporting Information includes

Freshwater minimal media (FMM) composition, µ-XCT image processing protocol, electron balance equation for bio-stimulated with carbon system (GHL and GHLN), electron balance equation for bio-stimulated with carbon and phosphate system (GHLP and GHLPN), Mineralogy of day 0 P-cement (SEM-EDS and XRD), PHREEQC data for different experiment points, FTIR Data for mineral precipitate in GHLPN system, weight loss %, 2D Orthoslice image of Day 0 and Day 6 cement tablet from GHLPN system, pore count increase (graph and 3D image of pore size), gel electrophoresis image, 16S rRNA gene sequencing (genus level).

## Notes

### Competing Interest Statement

The authors have declared no competing interest.

