## Supplementary material for "Impact of microbial metabolism on magnesium potassium phosphate cement under radioactive waste disposal relevant conditions"

### 1. PHREEQC data for different experiment points

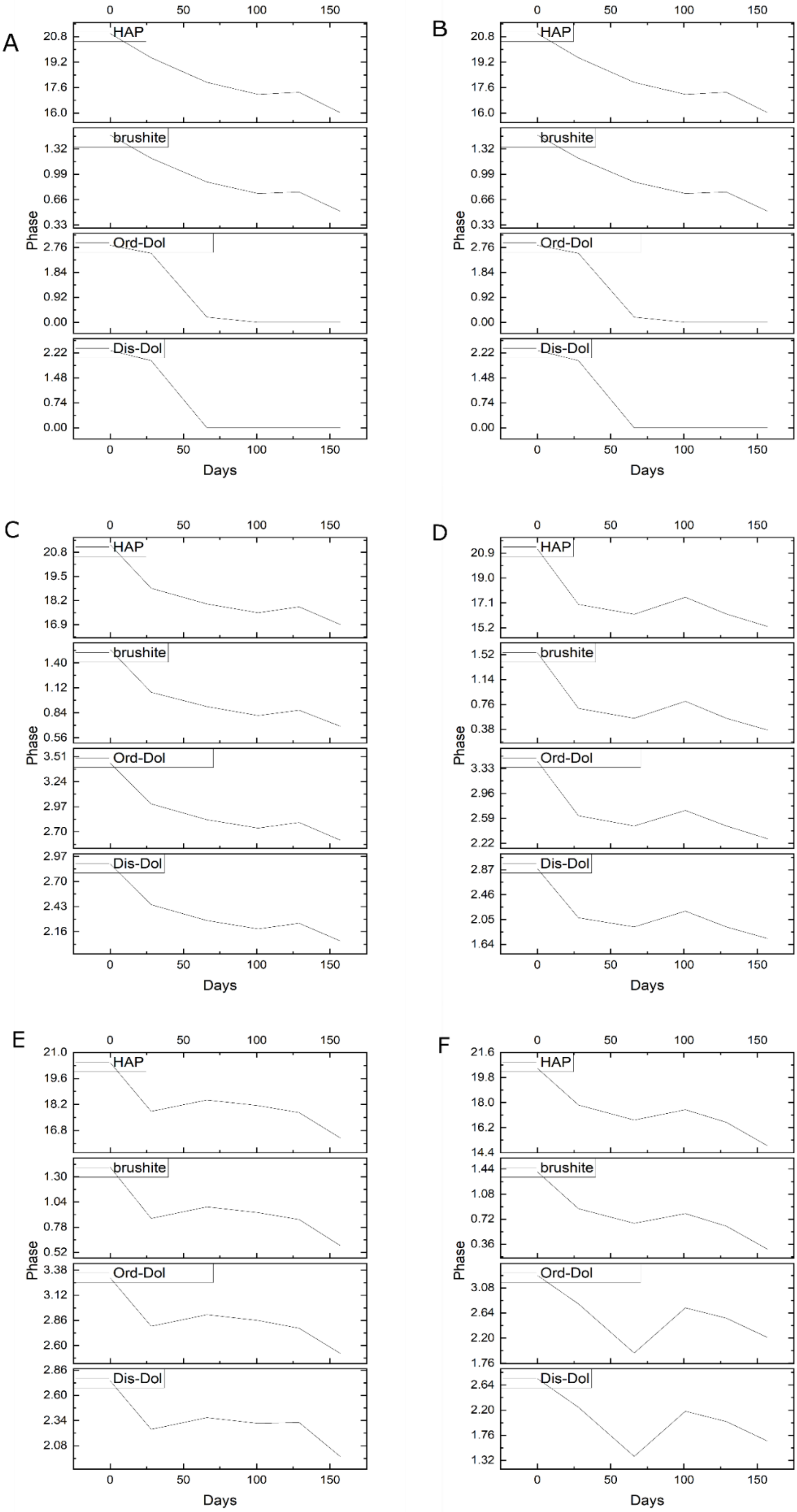



*Figure S1: PREEQC results for different possible phases at different time point of six-months experiment for (A) G, (B) GH, (C) GHL, (D) GHLN, (E) GHLP, and (F) GHLPN.*

### 2. Freshwater minimal media (FMM) composition and microcosm set-up

| System | HH enrichment | Lactate | Phosphate | Nitrate |
|---|---|---|---|---|
| **G** | | | | |
| **GH** | | | | |
| **GHL** | | | | |
| **GHLN** | | | | |
| **GHLP** | | | | |
| **GHLPN** | | | | |

*Table S1: Different system and component added in along with groundwater (30 mL) and MKPC tablets.*

| **Composition** | $NaHCO_3$ | $NH_4Cl$ | $K_2HPO_4$ | $NaNO_3$ | Sodium Lactate | Mineral Mix | Vitamin Mix | Yeast extract |
|---|---|---|---|---|---|---|---|---|
| **Amount** | o.336 g/L | 0.503 g/L | 0.749 g/L | 1.276 g/L | 1.688 g/L | 10 mL | 10 mL | 0.0252 g/L |

*Table S2: Composition of Freshwater Minimal Media (FMM) (Lovley et.al., 1984).*

### 3. Micro-XCT image processing protocol

For segmenting the pores from other phases in the cement samples, the following routine was performed: The scanned images were first cropped from all three sides (x, y, z axes), and a histogram of the data then generated. A segmentation threshold was applied to the cropped images to cover all the solid phases in the cement while excluding the pores and cracks. Segmentation was performed on the resultant image to separate the pores and different phases. The grow-shrink tool was initially used to remove any small unwanted pixel features that could create ambiguity with pores. Subsequently, the global thresholding tool was applied to differentiate between the various phases. Once the phases were successfully separated, the pores were selected and locked. The pore volumes and pore diameters were quantified using the EqDiameter function, with the sieve analysis conducted on the quantified pore data.

### 4. Electron balance equation for bio-stimulated with carbon and nitrate system (GHLN)

- pH around 9
- Total lactate added in 6 months = 90 mM
- Total nitrate added in 6 months = 90 mM
- Total acetate formed in 6 months = 45.53 mM

**Possible reaction ----->**

**Partial:** 45.53 mM Lactate + 45.53 mM Nitrate $\rightarrow$ 45.53 mM acetate + 45.53 mM $CO_2$ + 22.77 mM $N_2$ + $H_2O$

**Full:** 18.53 mM Lactate + 44.47 mM Nitrate $\rightarrow$ 55.59 mM $CO_2$ + 22.23 mM $N_2$ + $H_2O$

**Net Balance:** 64 mM Lactate + 90 mM Nitrate $\rightarrow$ 45.53 mM acetate + 101.12 mM $CO_2$ + 45 mM $N_2$ + $H_2O$

So, in the solution we will have

45.43 mM acetate

~ 45 mM of $N_2$ gas released

~101 mM $CO_2$ generated

Remaining lactate (25.9 mM) may go to minor fermentation products or biomass

Microbial decomposition of lactate

Lactate $\rightarrow$ Acetate + $CO_2$ + $H^+$ (1 mol lactate decompose into 1 mol acetate and 1 mol of $CO_2$)

At pH ~9, $CO_2$ remains as $CO_3^{2-}$

So, $Ca^{+2}$ + $CO_3^{2-}$ $\rightarrow$ $CaCO_3$

### 5. Electron balance equation for bio-stimulated with carbon and nitrate system (GHLN)

- pH around 9
- Total lactate added in 6 months = 90 mM
- Total nitrate added in 6 months = 90 mM
- Total acetate formed in 6 months = 38.84 mM

**Possible reaction ----->**

**Partial:** 38.84 mM Lactate + 38.84 mM Nitrate → 38.84 mM acetate + 38.84 mM $CO_2$ + 17.42 mM $N_2$ + $H_2O$

**Full:** 21.31 mM Lactate + 51.16 mM Nitrate → 63.93 mM $CO_2$ + 10.65 mM $N_2$ + $H_2O$

**Net Balance:** 60.15 mM Lactate + 90 mM Nitrate → 38.84 mM acetate + 49.49 mM $CO_2$ + 17.42 mM $N_2$ + $H_2O$

So, in the solution we will have

38. 84 mM acetate

~ 17.42 mM of $N_2$ gas released

~49.49 mM $CO_2$ generated

Remaining lactate (25.9 mM) may go to minor fermentation products or biomass

### 6. Mineralogy of P-cement

#### SEM-EDS

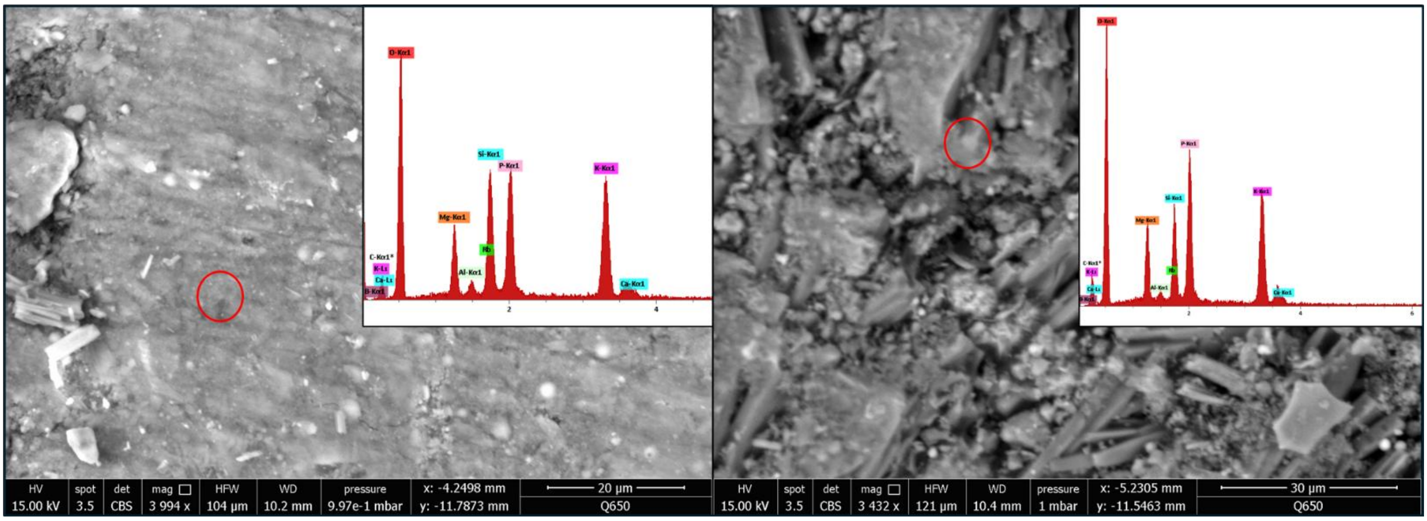


*Figure S2: SEM-BSE and EDS spectra of untreated MKPC tablets.*

#### XRD

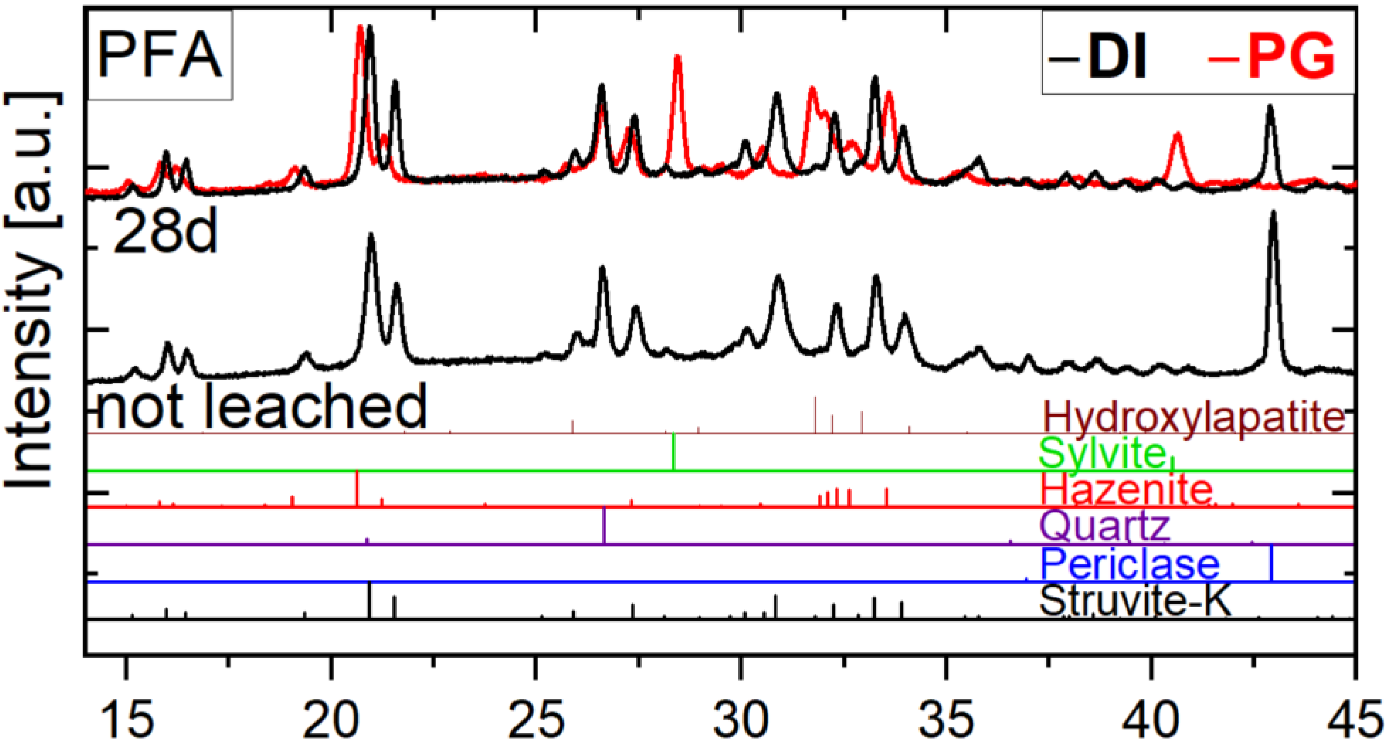


*Figure S3: XRD of MKPC not leached and after 28 days of leaching.*

### 7. SEM image comparison: Cement surface deposition vs precipitation from solution

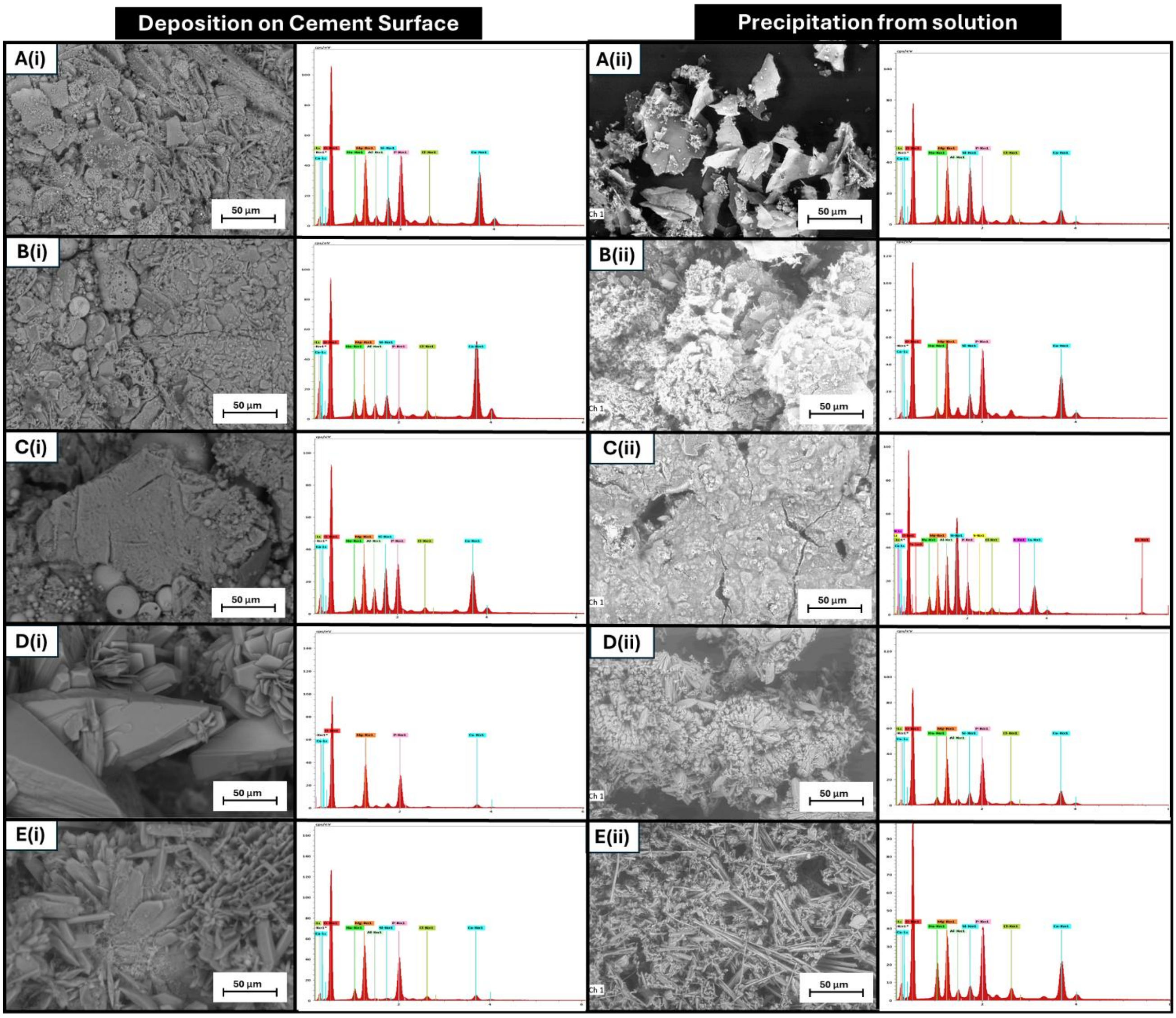


*Figure S4: SEM image and EDS comparison between (i) cement surface deposition and (ii) precipitation from the solution for (A) GH, (B) GHL, (C) GHLN, (D) GHLP, and (E) GHLPN system.*

### 8. FTIR Data of mineral precipitate in GHLPN

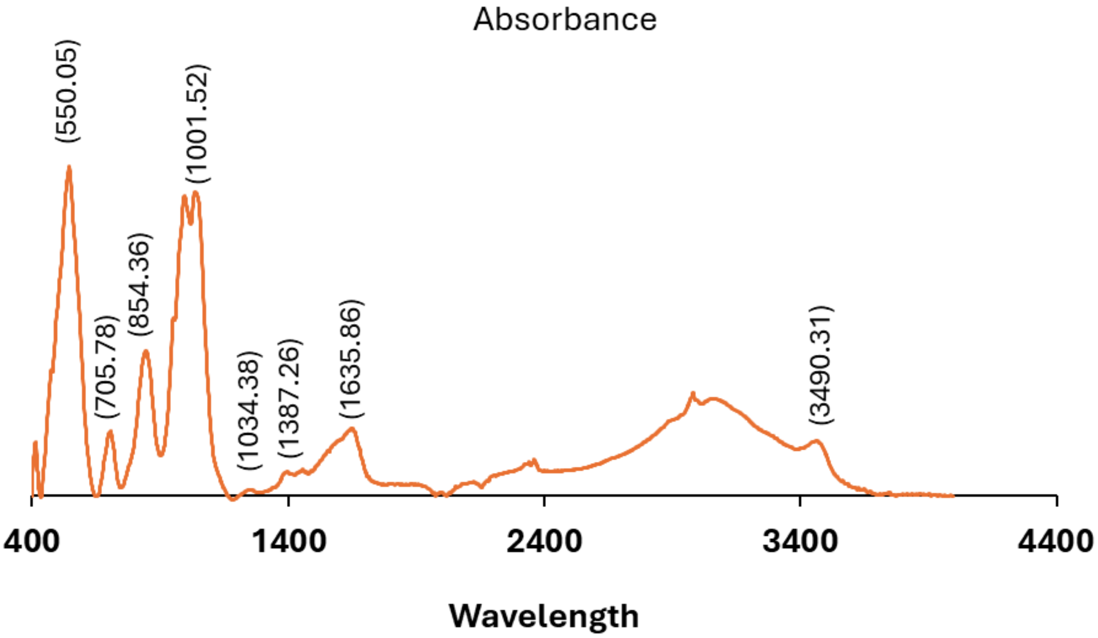


*Figure S5: FTIR Data of mineral precipitate in GHLPN system with phosphate and carbonate peaks.*

### 9. 2D Orthoslice image of Month 0 and Month 6 cement tablet from GHLPN system

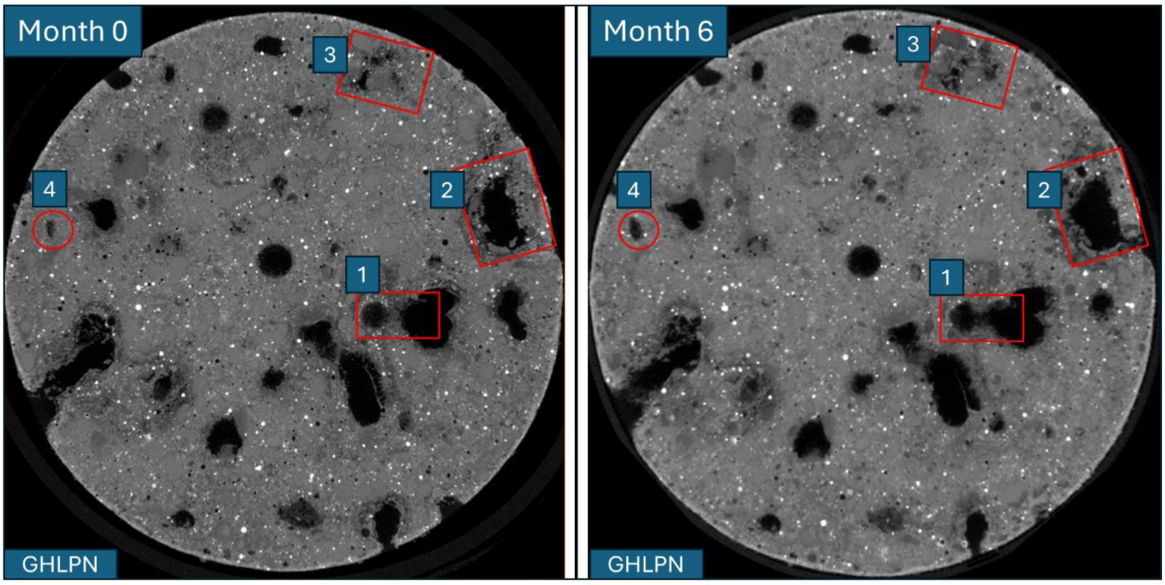


*Figure S6: Orthoslice comparison of month 0 and month 6 cement tablet from GHLPN system showing changes in pit size.*

### 10. Weight Loss % (Before vs After six months incubation)

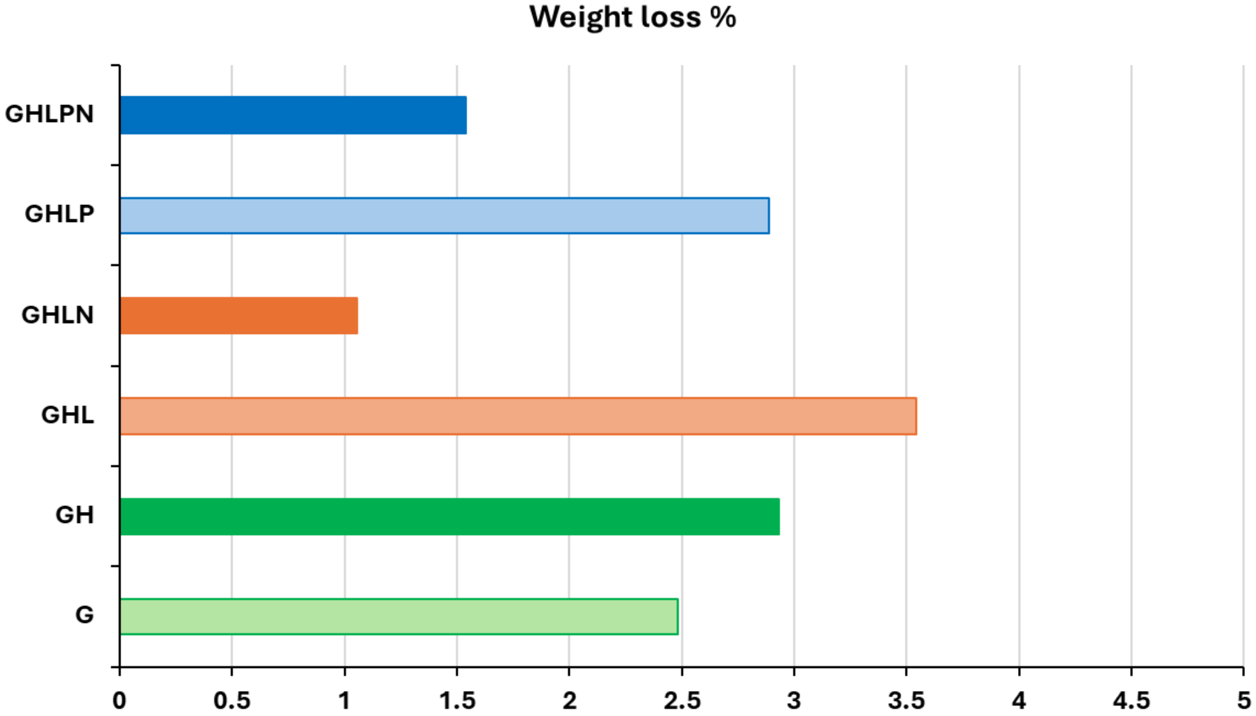


*Figure S7: Weight loss % in all the system of the experiment calculated using formula: ((before weight-after weight)/before weight) x100).*

### 11. Pore count increase (Graph and 3D images of pore size)

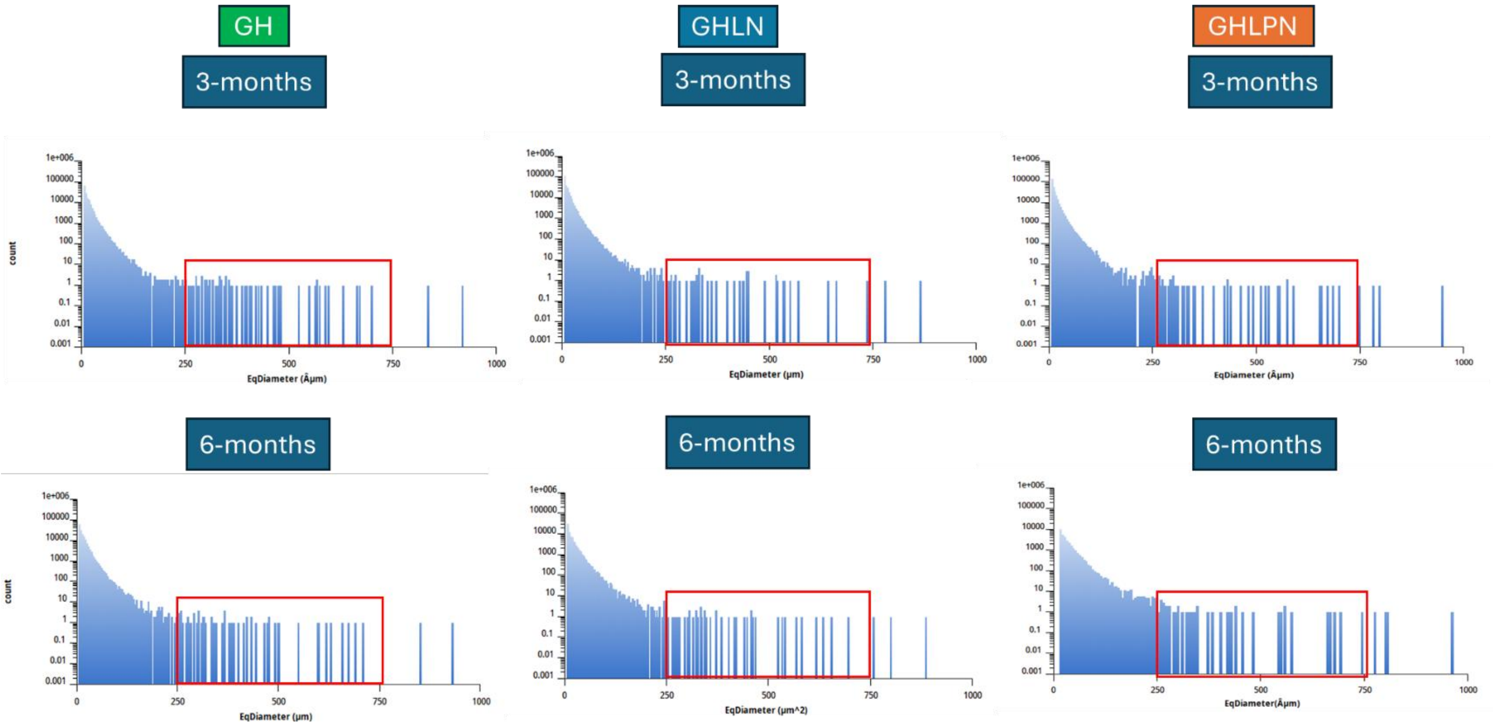


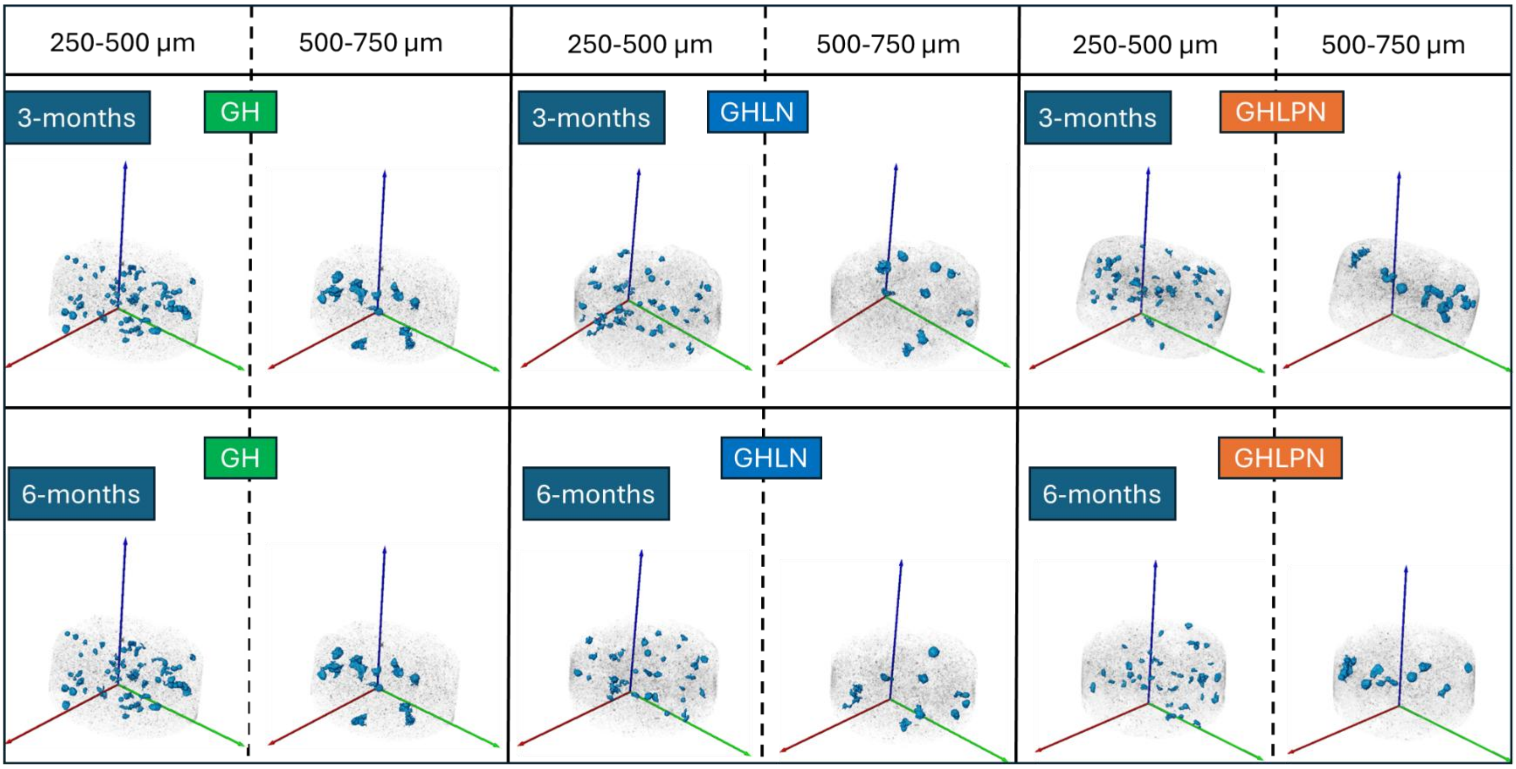


*Figure S8: Graph representing the pore count vs EqDiameter comparison (Above) and 3D visualization of pores with EqDiameter between 250-750 µm of month 0 to month 6 of GH, GHLN and GHLPN (Below)*

### 12. Gel electrophoresis image

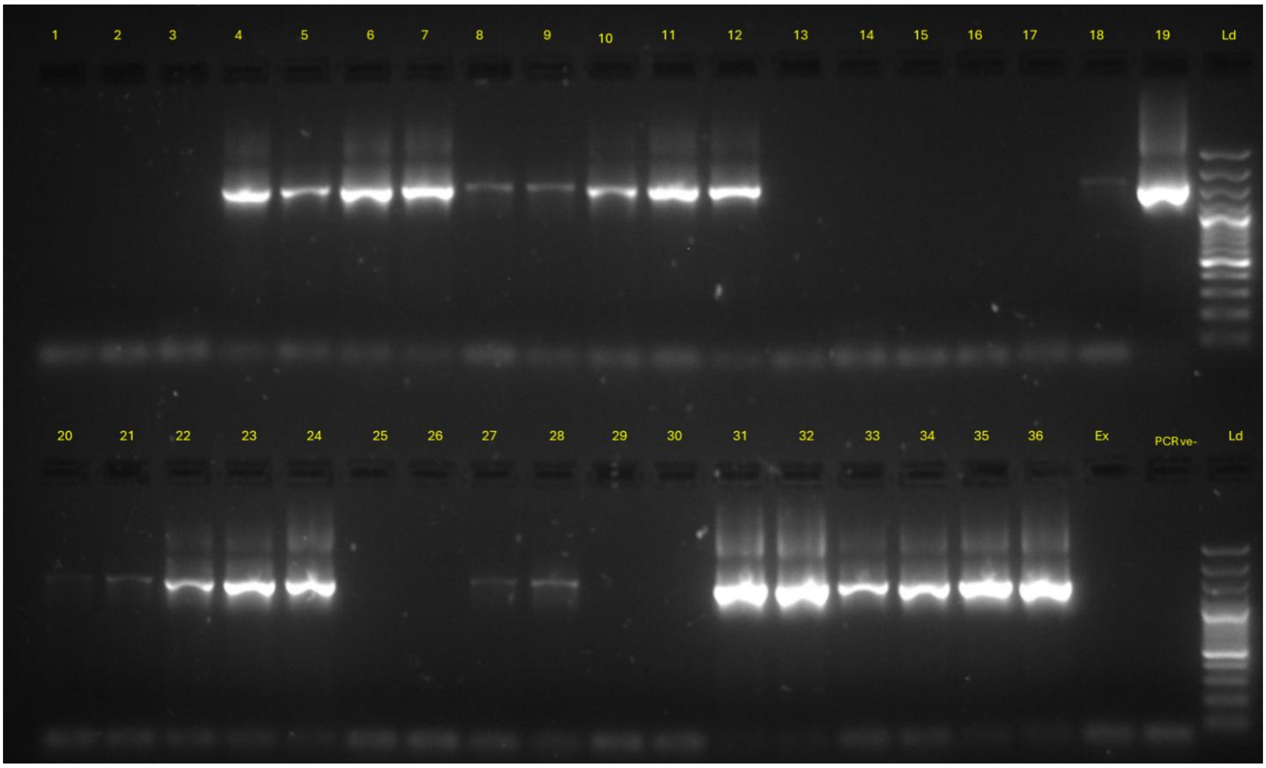



*Figure S9: Electro gel electrophoresis image of amplified DNA of microbial community at the starting and end of the 6 months experiment. No ladder represents no DNA detection for that treatment.*

### 13. 16S rRNA gene sequencing (genus level)

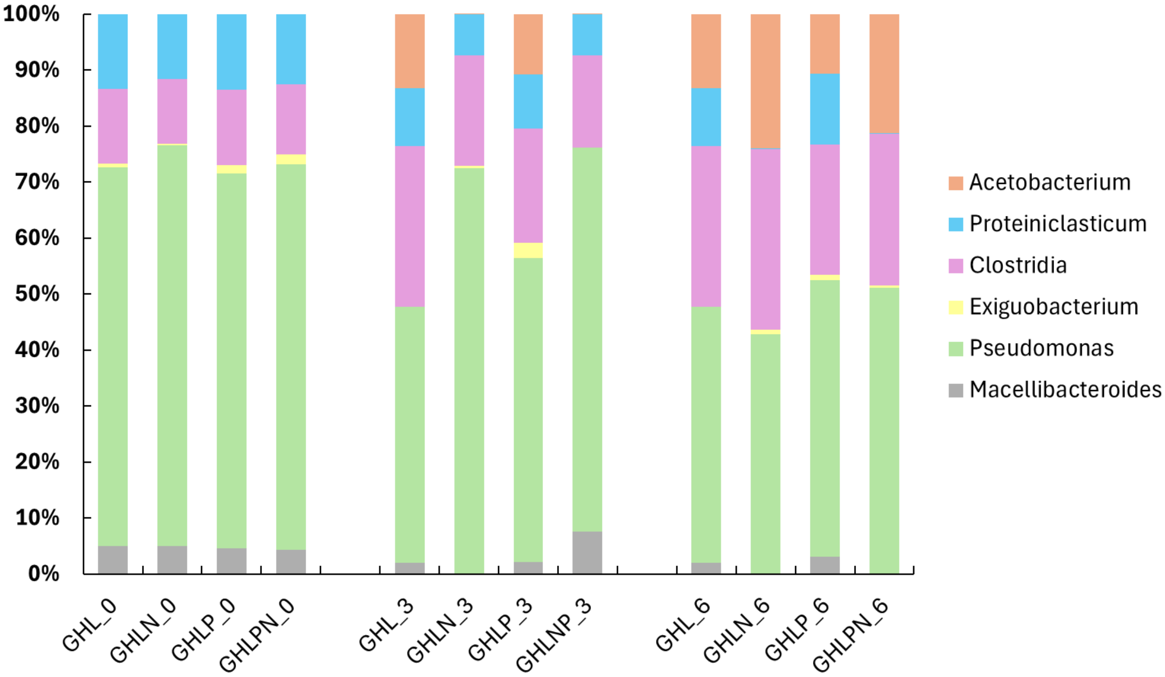



*Figure S10: 16S rRNA gene sequencing at genus level for GHL, GHLN, GHLP and GHLPN treatment at month 0, 3 and 6 for comparison.*

### 14. EDS Map for Co-location of Mg, Ca, and Fe

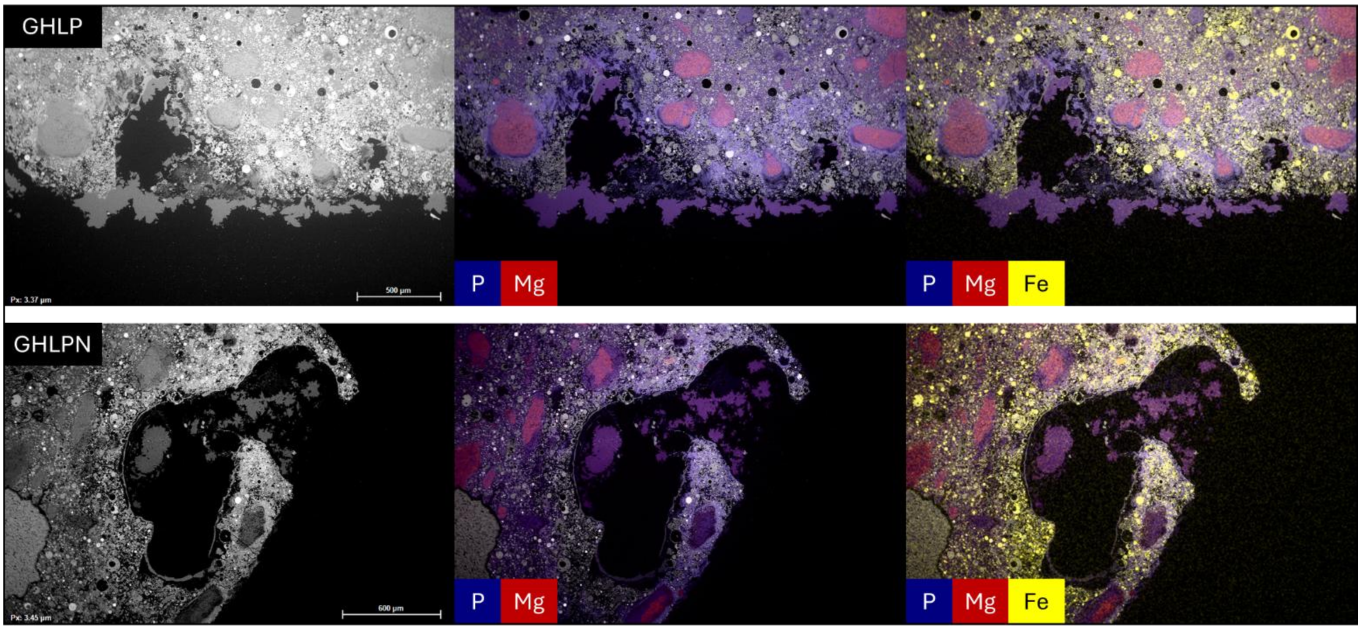


*Figure S11: EDS Map for GHLP (Above) and GHLPN (Below) showing co-location of Mg, Ca, and Fe which indicating formation of mineral assemblages of the surface precipitates.*
